# Lineage tracing reveals sustained growth arrest and therapy resistance of post-hypoxia GBM cells via KDM3A mediated H3K9me2 remodeling

**DOI:** 10.64898/2026.12.02.770854

**Authors:** Anirudh Sattiraju, Chenye Shen, Molly Estill, Siqi April Li, Nishant Soni, Sidhanta Nanda, Thenzing J. Silva-Hurtado, Valerie Marallano, Li Shen, Nadejda M. Tsankova, Alexander M. Tsankov, Roland H. Friedel, Hongyan Zou

**Affiliations:** Nash Family Department of Neuroscience, Icahn School of Medicine at Mount Sinai, New York, New York, USA; Department of Neurosurgery, Icahn School of Medicine at Mount Sinai, New York, New York, USA; Department of Pathology and Laboratory Medicine, Icahn School of Medicine at Mount Sinai, New York, New York, USA; Department of Genetics and Genomic Sciences, Icahn School of Medicine at Mount Sinai, New York, New York, USA

**Keywords:** Glioblastoma, therapy resistance, post-hypoxia, KDM3A epigenetics, H3K9me2 histone remodeling, growth-arrest/dormancy, DNA-damage repair, immune evasion, GBM recurrence

## Abstract

Glioblastoma (GBM) invariably recurs after therapy. A major contributing factor is tumor hypoxia, but the mechanisms are unclear and long-term cell fate of hypoxic GBM cells has not been mapped. Here, we designed a genetic hypoxia-lineage reporter to track hypoxia-exposed cells during GBM expansion and relapse. We show that both hypoxic and post-hypoxic cells sustain growth-arrest and DNA repair-competent state, but different regulatory mechanisms are engaged involving oxygen sensitive demethylase KDM3A and H3K9me2 modeling. Although KDM3A is induced in hypoxic GBM cells, its enzymatic activity requires oxygen, leading to biphasic H3K9me2 remodeling - H3K9me2^high^ in hypoxic zone (KDM3A inactive) and H3K9me^low^ in post-hypoxia (KDM3A active). Lineage tracing further revealed distinct migratory and immune-evasive phenotypes during hypoxia to post-hypoxia transition, with morphological transformation from rounded shape to fusiform alignment in chain migration, spatially shunning tumor-associated myeloid cells and cytotoxic T cells, and transcriptional shifts featuring chemotaxis, ECM remodeling, and immunosuppression. We further show that a subpopulation of post-hypoxic GBM cells can escape radiotherapy and contribute to GBM relapse by re-entering cell cycle. Pharmacological inhibition of KDM3A could reverse epigenetic reprogramming and enhance radio-sensitivity of post-hypoxia GBM cells by reawaking them from growth-arrested state while weakening DNA-repair and immune-evasion capability. Importantly, combined therapy of KDM3A inhibition with irradiation significantly reduced tumor burden. Collectively, our studies establish H3K9me2 as a sensitive histone mark that distinguishes hypoxic from post-hypoxic GBM cells and unveil a KDM3A-driven epigenetic mechanism that maintains post-hypoxic GBM cells in a growth-arrested but DNA repair-competent and immune-evasive state. KDM3A is a promising target to sensitize GBM to standard therapy by erasing the ‘post-hypoxia memory’ and reawakening hypoxia-exposed GBM cells from quiescence but therapy-resistant state.

## INTRODUCTION

Glioblastoma (GBM) is the most common and lethal primary brain cancer that invariably recurs ^1^. Despite maximal treatment with radiation and chemotherapy, median overall survival for patients with GBM remains under 15 months ^2^. A major contributing factor of therapy resistance is tumor hypoxia, as radiation therapy requires oxygen to elicit oxidative stress and DNA damage in tumor cells ^3^. However, the mechanisms governing the adaptive responses to hypoxia and the long-term fate of GBM cells exposed to hypoxia remain poorly understood.

GBM is characterized by pseudo-palisading necrosis, a histopathological hallmark that distinguishes it from lower-grade gliomas ^4^. Our recent study revealed that hypoxic GBM cells are non-proliferative, reside in pseudo-palisading regions, and release factors to attract and entrap tumor-associated myeloid cells (TAMs) and cytotoxic T lymphocytes (CTLs) and program them into an immunosuppressive state ^5^. Hence, tumor hypoxia further contributes to therapy resistance through growth-arrest and immunosuppression. However, in GBM models after radiation therapy we detected minimal hypoxic cells ^5^. This raises the questions whether hypoxic GBM cells transitioned into re-oxygenated (post-hypoxic) state in residual tumors, whether post-hypoxic cells are maintained in growth-arrested state, and to what extent can they escape therapy and contribute to GBM recurrence. Addressing these questions requires long-term lineage tracing of hypoxia-exposed cells to study whether they initiate migration, escape therapy, re-enter cell cycle, and interact with immune cells in primary GBM, and more importantly, in residual and recurrent GBM.

Here, we designed a tamoxifen-inducible genetic HIF-lineage reporter revealing that hypoxia-exposed GBM cells sustain growth-arrest and stress-resilience by inducing KDM3A, an oxygen-sensitive epigenetic remodeler of histone mark H3K9me2. During the transition from hypoxia to post-hypoxia, GBM cells underwent morphological transformation from rounded to fusiform shape and spatial reorganization from pseudo-palisades to chain-migration towards vascularized areas. Post-hypoxic GBM cells were also spatially separated from immune cells. Functional studies demonstrated that KDM3A enforces growth-arrest with DNA repair-competence and immunosuppressive state. Inhibition of KDM3A disrupted this epigenetic mechanism, reawakening post-hypoxic tumor cells and sensitizing them to radiotherapy. Critically, concomitant pharmacological inhibition of KDM3A and irradiation significantly reduced tumor burden in a murine in vivo GBM model. Together, our studies establish H3K9me2 as a histone mark of hypoxic cell state and unveil epigenetic regulator KDM3A as a potential target to sensitize GBM for therapies.

## RESULTS

### Post-hypoxic GBM cells sustain growth-arrest and display KDM3A induction and H3K9me2 remodeling

To examine the behavior of hypoxic cells in GBM, we have previously established a hypoxia reporter expressing fluorescent protein UnaG under the control of promotor containing HIF responsive elements (HRE-UnaG) ^5^. In intracranial transplant of murine GL261 GBM cells engineered with HRE-UnaG, UnaG^+^ hypoxic cells were detected in pseudo-palisading regions, with low expression of proliferation marker Ki67 (**Fig. S1A**). Analysis of single cell RNA-sequencing (scRNA-seq) of GL261 transplant ^5^ revealed an inverse relationship between cell cycling scores and hypoxia signature scores of UnaG^+^ cells, further supporting the link of hypoxia and growth-arrest (**Fig. S1B**; **Table S1**). Notably, UnaG^+^ hypoxic cells displayed mesenchymal-like cell state ^6^ **(Fig. S1B)**.

To examine whether post-hypoxic GBM cells remain in a growth-arrested state, we cultured GL261 cells under hypoxia (1% oxygen tension) for 2 days, followed by reoxygenation for 2 days (**Fig. 1A**). Notably, Post-hypoxic GL261 cells continued to display low Ki67 expression, indicating sustained growth arrest (**Fig. 1A**).

**Figure 1.**
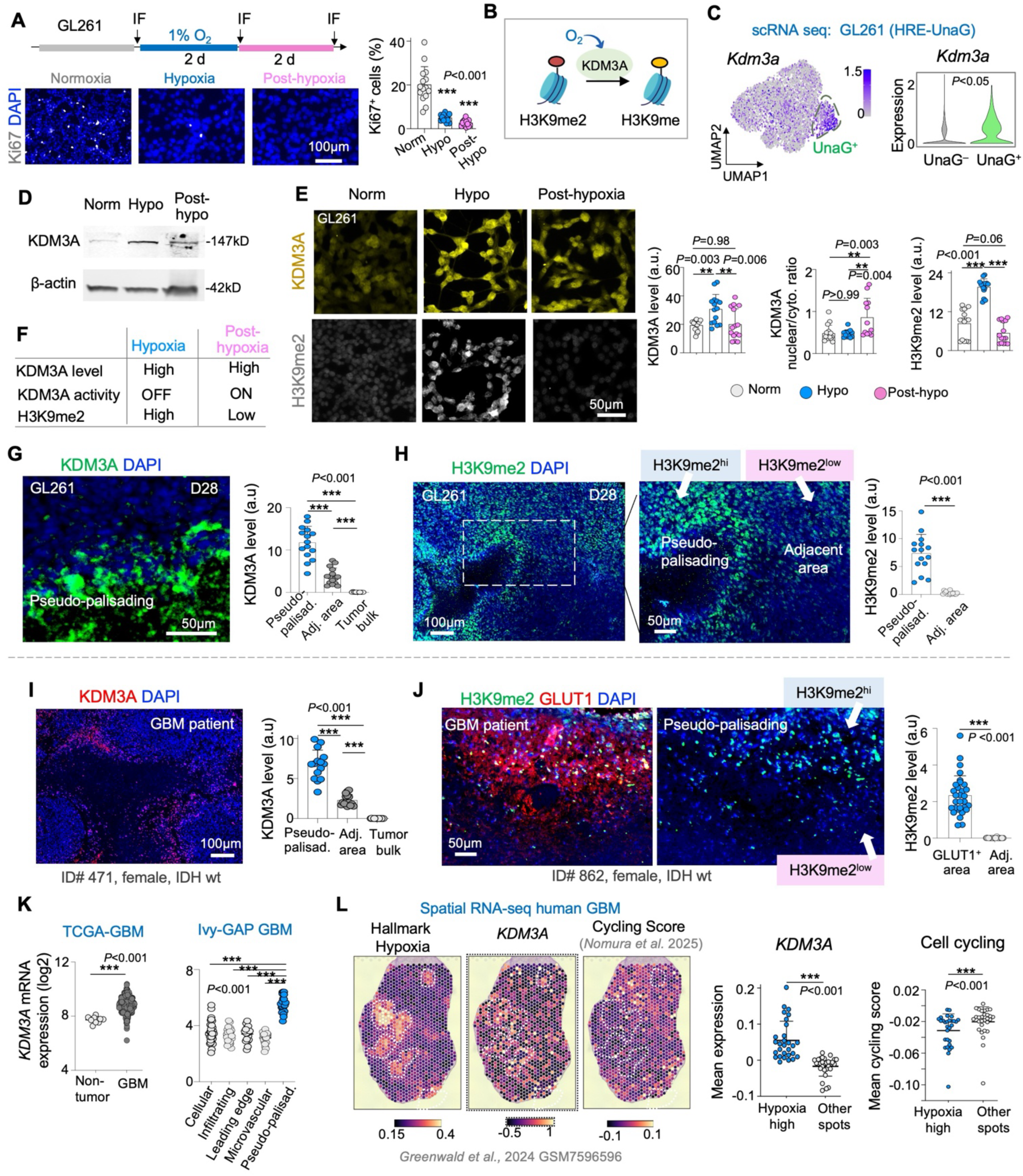
Post-hypoxic GBM cells sustain growth arrest and remodel H3K9me2 marks. **A)** Cultured murine GL261 cells express low levels of proliferation marker Ki67 in hypoxia and post-hypoxia conditions. Quantifications from three independent cultures for each condition (n=15 fields per condition). One-way ANOVA followed by Tukey’s multiple-comparisons test. **B)** Diagram of oxygen-dependent enzymatic demethylation of H3K9me2 by KDM3A. **C)** Single cell RNA-seq data of intracranial GL261-HRE-UnaG tumor reveals high expression of *Kdm3a* in UnaG^+^ GBM cells. **D)** Western blot of GL261 cell lysates shows upregulation of KDM3A in hypoxia and post-hypoxia conditions. **E)** Immunofluorescence of GL261 cells demonstrates upregulation of KDM3A in both hypoxic and post-hypoxic conditions, while H3K9me2 levels were high in hypoxia but low in post-hypoxia. Note nuclear translocation of KDM3A in post-hypoxia. Quantifications from three independent cultures each (n=5-15 fields per condition). One-way ANOVA followed by Tukey’s multiple-comparisons test. **F)** Table summarizes KDM3A expression and activity in hypoxic or post-hypoxic GBM cells. **G)** IF of GL261 intracranial transplant at D28 shows KDM3A upregulation in pseudo-palisading region. Quantification from n=15 fields per group. One-way ANOVA followed by Tukey’s multiple-comparisons test. **H)** IF images reveal biphasic H3K9me2 remodeling, high in pseudo-palisading and low in adjacent areas. Quantification from n=15 fields per group. Unpaired two-tailed *t*-test. **I)** IF of human GBM patient specimen shows KDM3A upregulation in pseudo-palisading region (for quantification, n=15 fields per group). **J)** High levels of H3K9me2 were detected in hypoxic (GLUT1^+^) pseudo-palisading region (n=30 fields per group). Unpaired two-tailed *t*-test. **K)** *KDM3A* gene expression is upregulated in GBM patient samples (TCGA-GBM RNA-seq dataset; n=539 patients). *KDM3A* expression is higher in pseudo-palisading region of GBM patient samples (IvyGAP dataset). **L)** Spatial transcriptomics analysis of GBM patient samples (10x Visium, *Greenwald et al.*, 2024) shows *KDM3A* upregulation in spots with high scores for Hallmark Hypoxia signature and low scores for cell cycling (*Nomura et al.*, 2025). For quantification, spots from n = 29 patients were assigned by their hypoxia signature score into two groups. Graphs show mean values ± s.d.; ***, *P*<0.001; **, *P*<0.01; *, *P*<0.05.

To investigate whether epigenetic mechanisms might be involved in sustained growth-arrest of post-hypoxic GBM cells, we analyzed GL261 scRNA-seq data for expression changes of epigenetic modifiers. Among the differentially expressed genes (DEGs) between UnaG^+^ hypoxia and UnaG^-^ GBM cells (log_2_FC>0.25, *P_adj_*<0.05), only two histone modifiers showed significant expression changes, i.e., *Kdm3a* (lysine demethylase 3A) and *Jmjd6* (Jumonji domain containing 6) (**Table S2**). Both are JmjC domain-containing, iron/2-oxoglutarate-dependent dioxygenases, but they target different histone residues: KDM3A removes methyl groups from lysine residues of mono- and di-methylated lysine 9 of histone 3 (H3K9me1/me2) ^7^, whereas JMJD6 removes methyl group from arginine residues ^8^. In subsequent studies, we focused on KDM3A, a hypoxia-response gene (induced by hypoxia), but its enzymatic activity requires oxygen ^9^ (**Fig. 1B**).

Feature plot and violin plots from GL261 scRNA-seq data confirmed higher expression of *Kdm3a* in UnaG^+^ than UnaG^-^ cells (**Fig. 1C**), whereas other members of the KDM family did not show significant changes (**Fig. S1C**). Western blotting demonstrated elevated KDM3A protein levels in both hypoxic and post-hypoxic GL261 cells relative to normoxia (**Fig. 1D**). Hypoxia-induced KDM3A upregulation was also observed by immunostaining, with reoxygenation also triggering nuclear translocation of KDM3A (**Fig. 1E**). In comparison, the H3K9me2 histone mark displayed a biphasic remodeling-H3K9me2^hi^ under hypoxia and H3K9me2^low^ under post-hypoxia-, consistent with oxygen-dependent KDM3A activity (**Fig. 1E**). Similar findings were also observed in a murine GBM stem cell (GSC) line derived from a genetic mouse model of GBM (**Fig. S1D**). These in vitro results indicate that hypoxia exposure triggers KDM3A induction and biphasic H3K9me3 remodeling in GBM cells: H3K9me2^hi^ in hypoxia (KDM3A inactivation) and H3K9me2^low^ upon reoxygenation (**Fig. 1F**).

We next examined in vivo epigenetic remodeling. Intracranial GL261 transplant displayed KDM3A upregulation and biphasic histone remodeling in pseudo-palisading regions: H3K9me2^hi^ in hypoxic zones (KDM3A inactivation) and H3K9me2^low^ in neighboring areas (KDM3A activation) (**Fig. 1G, H**). Similar pattern was also detected in another murine orthotopic transplant of CT2A GBM model (**Fig. S1E**).

To assess if these epigenetic changes also occur in patient-derived orthotopic xenograft models (PDOX), we introduced the HRE-UnaG reporter in a human GSC line SD3 ^10^. At 8 weeks after intracranial transplantation into SCID mice, UnaG^+^ hypoxic GBM cells were detected in vascular poor areas (**Fig. S2A**). Analysis of scRNA-seq of SD3 transplant ^11^ revealed that UnaG^+^ hypoxic GBM cells displayed mesenchymal-like state and high enrichment scores for a quiescence gene signature established previously ^12^ (**Fig. S2B**) and also expressed *KDM3A* at higher levels than UnaG^-^ cells (**Fig. S2C**). Similar to murine GBM cells, SD3 GSCs cultured under hypoxia upregulated KDM3A protein, while post-hypoxic SD3 cells displayed nuclear translocation of KDM3A, with H3K9me2 showing biphasic remodeling (**Fig. S2D**). In SD3 intracranial transplants, H3K9me3^hi^ was detected in GLUT1^+^ hypoxic zones (**Fig. S2E**). Additionally, RNA-seq analysis of two other patient-derived GSC lines, UCA and UNB ^13^, also confirmed induction of *KDM3A* by hypoxia (**Fig. S2F**).

Similar epigenetic changes were also detected in human GBM patient specimens (**Fig. 1I, J**; **Table S3**). Moreover, analysis of human TCGA-GBM RNA-seq dataset showed upregulation of *KDM3A* in GBM compared to non-tumor tissue, while analysis of IVY-GAP dataset from region-specific micro-dissected tumor tissues revealed highest *KDM3A* expression in pseudo-palisading regions (**Fig. 1K**). Furthermore, spatial transcriptomic analysis of 10X Visium data from 29 GBM patients ^14,15^ showed that tumor areas with high scores for Hypoxia Hallmark signature displayed higher *KDM3A* expression and lower scores for Cycling signature ^16^, consistent with growth arrest (**Fig. 1L**; **Fig. S3; Table S4**). Together, both PDOX and human GBM results reveal H3K9me2 as a histone marker for the hypoxic niche, with H3K9me2^hi^ marking hypoxic state and H3K9me2^low^ marking post-hypoxic state.

### KDM3A controls cell cycle checkpoint and DNA repair/stress response pathways in post-hypoxic GBM cells

To identify gene pathways affected by hypoxia exposure, we profiled transcriptomes of GL261 cells under different oxygenation conditions (**Fig. 2A**). Principal component analysis (PCA) revealed transcriptionally distinct states, with hypoxia inducing the largest transcriptomic shift that accounted for 90.3% of variance (PC1), whereas reoxygenation accounted for only 5.5% variance (PC2) (**Fig. 2A**).

**Figure 2.**
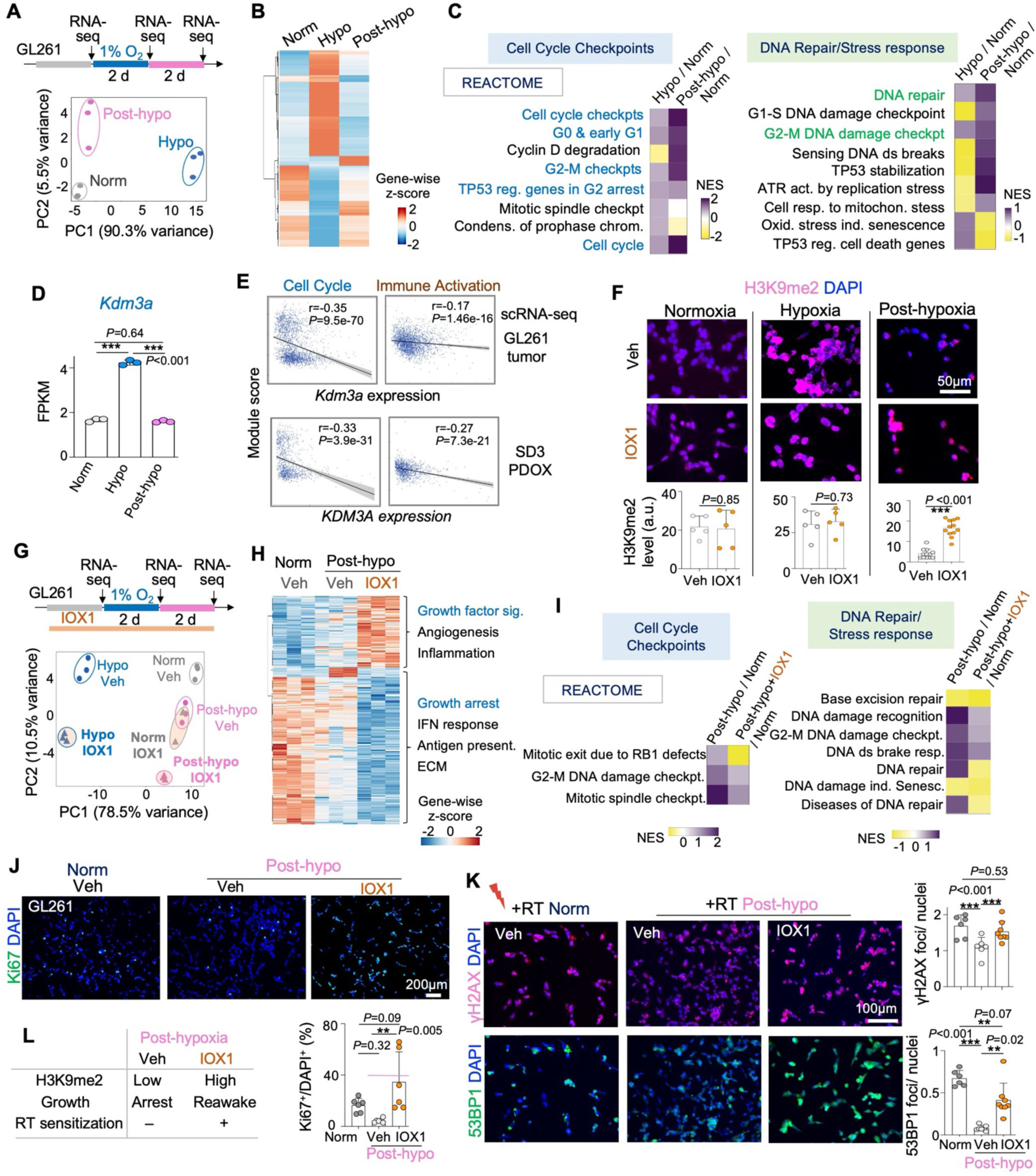
KDM3A controls proliferative arrest and DNA repair in post-hypoxic GBM cells. **A)** Top, experimental scheme of RNA-seq study of GL261 cells cultured in different oxygen conditions. Principal component analysis illustrates distinct transcriptional states in hypoxia and post-hypoxia compared to normoxia. **B)** Heatmap of differentially expressed genes (DEGs) showcases hypoxia-induced shifts, most of which were reversed post-hypoxia, but a set of unique post-hypoxia DEGs was detectable. **C)** Enrichr/Reactome analyses reveal shared but also unique cell cycle checkpoint and DNA repair/stress response pathways in hypoxia and post-hypoxia compared to normoxia. **D)** RNA-seq data of GL261 cells reveals induction of *Kdm3a* in hypoxia and return to baseline in post-hypoxia. **E)** Correlation analysis of single cell RNA-seq data from GL261 and SD3 GSC tumors for gene expression of *Kdm3a*/*KDM3A* and gene module scores for Cell Cycle and Immune Activation. **F)** Immunostaining of GL261 cells shows that treatment with KDM3A inhibitor IOX1 restored H3K9me2 levels in post-hypoxia. Quantifications from three independent cultures (n=5-12 fields per condition). Unpaired two-tailed *t*-test. **G)** Top, experimental scheme of RNA-seq of GL261 cells under different oxygen conditions with or without IOX1 treatment. Bottom: PCA indicates IOX1-induced shift of transcriptional states (along PC2). **H)** Heatmap shows effect of IOX1 treatment on the DEGs in post-hypoxia. **I)** Enrichr/Reactome analyses show the impact of IOX1 treatment on cell cycle checkpoint and DNA repair/stress response pathways in post-hypoxic conditions. **J)** IF of GL261 cells shows that IOX1 treatment increased Ki67 in post-hypoxia. Quantification from three independent cultures (n=6 fields per condition). One-way ANOVA followed by Tukey’s multiple-comparisons test. **K)** Irradiation of GL261 cells (2 Gy) induced γH2AX and 53BP1 in normoxia condition, both were lower in post-hypoxia, but reversed by IOX1 treatment. Quantification from three independent cultures (n=6-8 fields per condition). One-way ANOVA followed by Tukey’s multiple-comparisons test. **L)** Table summarizing the effects of KDM3A inhibitor IOX1 on post-hypoxic GBM cells. Graphs show mean values ± s.d.; ***, *P*<0.001; **, *P*<0.01; *, *P*<0.05.

Triplicate samples of each condition clustered close to each other. Hierarchical clustering of variable genes further revealed a prominent hypoxia-induced transcriptional shift, which was largely reversed upon reoxygenation, although some genes remained altered in post-hypoxia (**Fig. 2B**).

Comparative Ingenuity Pathway Analysis (IPA) of the two sets of DEGs (hypoxia/normoxia and post-hypoxia/normoxia) revealed enrichment of cell cycle checkpoint pathways shared by both hypoxia and post-hypoxia conditions, i.e., G0 and early G1, G2-M checkpoints, TP53-regulatd genes in G2 arrest, but distinct pathways were also identified, i.e., hypoxic cells enriched for mitotic spindle checkpoint and condensation of prophase chromatin, whereas post-hypoxic cells enriched for cyclin D degradation (**Fig. 2C**). Comparative IPA also revealed that both hypoxia and post-hypoxia featured DNA repair and stress responses, with shared (e.g., DNA repair, G2-M DNA damage checkpoint), but also distinct pathways, with hypoxic cells engaging oxidative stress induced senescence and TP53-regulated cell death genes, and post-hypoxia cells engaging G1-S DNA damage checkpoint, sensing DNA double strand breaks, TP53 stabilization, ATR activated by replication stress, cell response to mitochondria stress (**Fig. 2C**).

Moreover, gene set enrichment analysis (GSEA) showed that as compared to normoxia, both hypoxia and post-hypoxia inactivated interferon alpha (IFNα) and IFNγ response pathways (signifying immunosuppression), while both induced growth-arrest signaling, although involving different pathways, e.g. hypoxic cells inactivated KRAS signaling, whereas post-hypoxic cells activated G2M checkpoint, mitotic spindle, and p53 pathways (**Fig. S4A**). Comparative IPA of the DEGs highlighted that hypoxic cells displayed high activation z scores for metabolism and stress response, while post-hypoxic cells displayed higher scores for growth signaling and immune pathways (**Fig. S4B**; **Table S5, S6**).

Direct comparison of post-hypoxia and hypoxia transcriptomes revealed downregulation of canonical hypoxia-response genes in post-hypoxic cells, e.g., *Slc2a1* (GLUT1), *Vegfa*, *Car9*, *Bnip3*, *Pdk1*, *Aldoa*, *Ankrd37*, *Bhlhe40,* and also *Kdm3a,* but upregulation of ECM genes, e.g., *Fgfr3*, *Reps2*, *Neto1*, *Slc26a2*, *Col9a2*, and *Reln* (**Fig. S4C; Table S7**). This was also confirmed by Gene Ontology enrichment analysis, showing that post-hypoxic GBM cells activated ECM and chemotaxis pathways (suggesting invasion-priming), but hypoxia activated metabolism and immune signaling (**Fig. S4D**). GESA revealed similar findings (**Fig. S4E**). On the level of individual genes, hypoxic and post-hypoxic cells exhibited distinct expression patterns for genes related to cell cycle regulation (**Fig. S4F**).

Analysis of *Kdm3a* expression confirmed its induction by hypoxia, which returned to baseline in post-hypoxia (**Fig. 2D**) (even though KDM3A protein levels remained elevated, see Fig. 1E). Moreover, scRNA-seq analysis of GL261 and SD3 PDOX revealed a negative correlation between *Kdm3a* expression and module scores for Cell Cycle and Immune Activation (**Fig. 2E**), supporting a link of KDM3A with growth arrest and immunosuppression.

For functional evaluation of KDM3A, we treated GL261 cells with IOX1, a small molecule inhibitor with the low IC_50_ for KDM3A ^17^ (**Fig. S5A**). Immunostaining confirmed that IOX1 treatment maintained high H3K9me2 levels in post-hypoxic cells but had no effect in normoxia or hypoxia condition where KDM3A was expressed at low levels or enzymatically inactive, respectively (**Fig. 2F**).

We next performed RNA-seq of GL261 cells with IOX1 treatment (**Fig. 2G**). PCA and heatmap showed that while oxygen tension accounted for 78.5% variance (PC1), IOX1 treatment accounted for 10.5% variance (PC2) (**Fig. 2G**), indicting a modulatory effect of KDM3A inhibition. Focusing on post-hypoxia, IOX1 treatment resulted in upregulation of proliferation and inflammation genes, whereas growth arrest and ECM remodeling genes were downregulated (**Fig. 2H**; **Fig. S5B**; **Table S8, S9**).

Consistently, comparative Reactome enrichment analysis showed that IOX1-treated post-hypoxic GBM cells exhibited lower enrichment scores for cell cycle checkpoints and DNA repair/stress response pathways (**Fig. 2I**), while immunosuppression and cryoprotection gene pathways were inactivated (**Fig. S5C**). Heatmaps further showcased upregulation of cell cycle and DNA repair genes in both hypoxia and post-hypoxia, which was reversed by IOX1 under post-hypoxia but not hypoxia condition (**Fig. S5D**).

We validated these results in GBM cell culture assays. First, immunostaining showed that KDM3A inhibition by IOX1 promoted proliferation of post-hypoxic cells, shown by proliferation marker Ki67, EdU incorporation, and phospho-histone H3 (pH3) labeling (**Fig. 2J**; **Fig. S5E, F**). IOX1 treatment under post-hypoxia also increased oxidative damage shown by CellRox live-cell labeling (**Fig. S5G**). To assess DNA damage repair capability, we irradiated GL261 cells (2 Gy), which induced DNA damage markers γH2AX and 53BP1 (**Fig. 2K**). Both markers were significantly reduced under post-hypoxia, indicating enhanced DNA repair capability, but they were reserved by IOX1 treatment (**Fig. 2K**). This also applied to irradiated CT2A cells treated with IOX1 (**Fig. S5H**). Together, KDM3A inhibition reverses growth-arrest of post-hypoxic GBM cells while reducing DNA repair capability.

### HIF lineage tracer reveals H3K9me3 remodeling in post-hypoxic GBM cells in vivo

To study the behavior of post-hypoxic cells in vivo, we designed a genetic HIF lineage tracer with two components: first, CRISPR/Cas9-mediated insertion of a loxP-STOP-loxP-tdTomato (tdTom) cassette into the *Rosa26* locus, and second, lentiviral HRE-CreERT2 for tamoxifen-inducible tagging of GBM cells upon hypoxia exposure (**Fig. 3A, B**). Engineered GL261 cells induced tdTom expression upon hydroxytamoxifen (4-OHT) and hypoxia exposure, which was sustained after reoxygenation (**Fig. 3C; Fig. S6A**). Control study showed minimal tdTom leakage in GMB cells exposed by 4-OHT under normoxia and low serum media (**Fig. S6B**).

**Figure 3.**
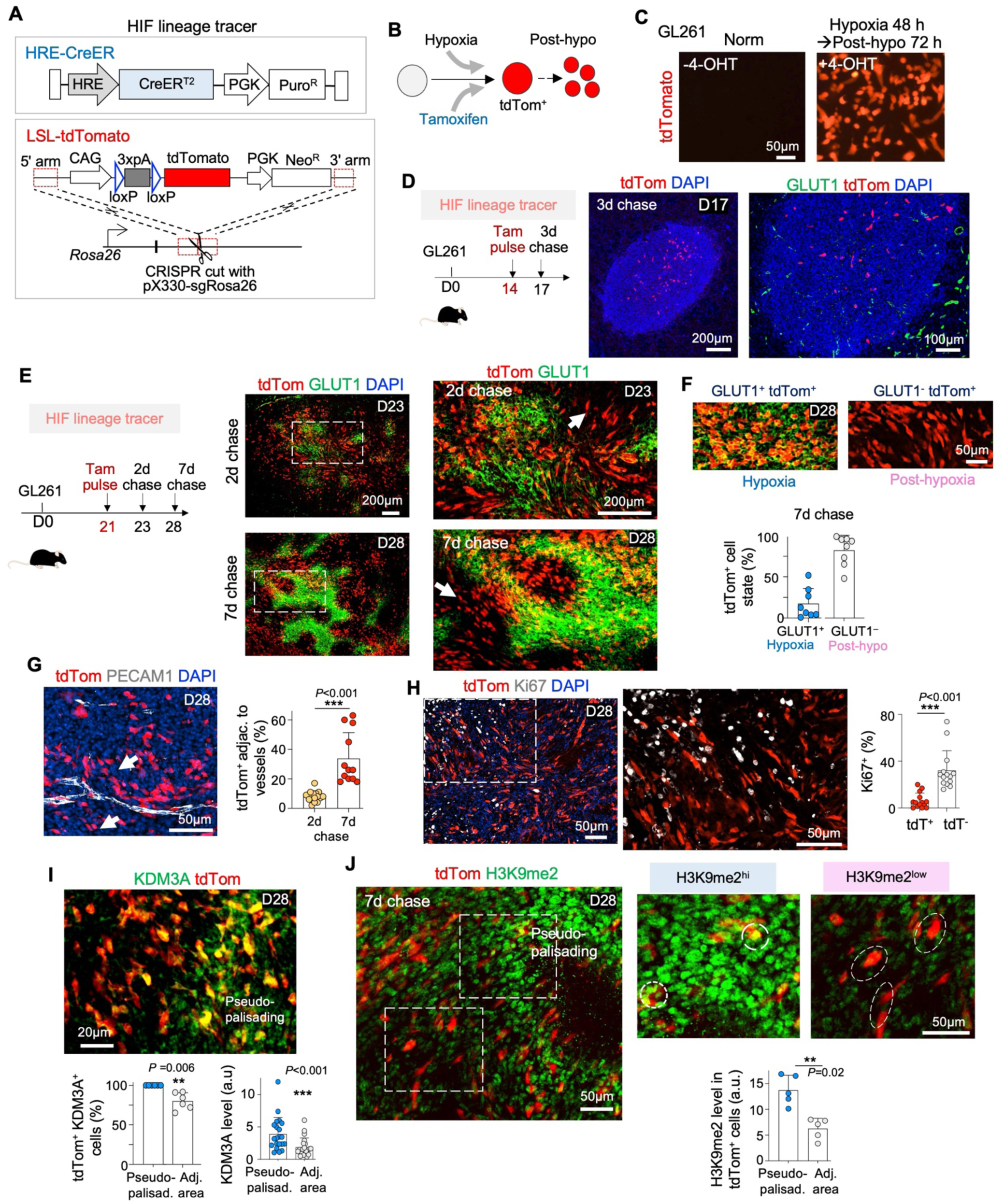
HIF lineage tracer reveals post-hypoxic GBM cells migrating away from pseudo-palisading areas, with H3K9me2^low^ and growth arrested state. **A)** Components of genetic HIF lineage tracer. **B)** Activation of HIF lineage tracer upon hypoxia exposure and tamoxifen pulse. **C)** Validation of tracer activation in GL261 cells by hypoxia and tamoxifen (4-OHT); activation of tracer is permanent, even after returning to normoxia. **D)** Left, timeline of in vivo tamoxifen (Tam) pulse and chase study of HIF lineage cells. Right, IF analysis of tumor sections reveals sparse tdTom^+^ HIF-lineage cells with tamoxifen pulse at D14 and 3-day chase. Note that tumor lacks pseudo-palisading areas at D17. **E)** Left, timeline of HIF lineage tracing in GL261 transplant. Right, IF imaging at 2 d and 7 d chase (from day 21 on) reveals distinct spatial patterns of tdTom^+^ cells in relation to GLUT1^+^ pseudo-palisading hypoxic zones. Arrows point to fusiform-shaped tdTom^+^ cells in longitudinal alignment in GLUT1^-^ areas. **F)** tdTom^+^ cells at 7-d chase either in persisting hypoxia (GLUT1^+^) or post-hypoxia (GLUT1^-^), with morphological transition from rounded to fusiform shape. The majority of tdTom^+^ cells had made the transition to post-hypoxia at the 7-day chase. Quantification from three mice (n=8 fields per group). **G)** IF image shows tdTom^+^ cells settling near blood vessels (PECAM1^+^) at 7-day chase. Quantification from three mice (n=12-15 fields per group) highlights tdTom^+^ cells transitioned to vascularized zones. Unpaired two-tailed *t*-test. **H)** IF of GL261 tumor shows that tdTom^+^ cells remained Ki67 low at 7-day chase compared to tdTom^-^ cells. Quantification from three mice (n=14 fields per group). Unpaired two-tailed *t*-test. **I)** IF staining shows elevated KDM3A expression in tdTom^+^ cells in pseudo-palisades compared to adjacent areas. Quantification from n=6 fields. **J)** tdTom^+^ cells that remained in pseudo-palisades displayed H3K9me2^hi^, while tdTom^+^ cells in adjacent areas displayed H3K9me2^low^. Circles indicate examples of individual cells. Quantifications from three mice each (n=5 fields per condition). Unpaired two-tailed *t*-test. Graphs show mean values ± s.d.; ***, *P*<0.001; **, *P*<0.01; *, *P*<0.05.

In GL261 intracranial transplants, tamoxifen pulsing (50 mg/kg, i.p. x1) at D14 followed by 3-day chase resulted in tdTom labeling of HIF-lineage cells in tumor interior (**Fig. 3D**). Of note, minimal GLUT1^+^ hypoxia zones were detected at D17, thus HIF signaling was already active in early-stage GBM before the emergence of large pseudo-palisading necrosis. Control studies revealed minimal leakage of the tdTom reporter without tamoxifen **(Fig. S6C**).

We next performed tamoxifen pulsing at D21, followed by 2-day or 7-day chase (**Fig. 3E**). Co-staining with GLUT1 revealed that tdTom^+^ cells were less likely residing in GLUT1^+^ pseudo-palisading regions at 7-day chase than at 2-day chase, indicating tdTom^+^ cells moving away from hypoxic zones (**Fig. 3E**). Consistently, tdTom^+^ cells shifted from a rounded morphology to fusiform shape in longitudinal alignment during the transition from acute hypoxia to post-hypoxia (**Fig. 3E, F**), reminiscent of chain migration or onco-streams characterized in our recent study ^11^. In late-stage GBM with prominent pseudo-palisading necrosis, majority of tdTom^+^ cells (∼80%) had settled in oxygenated GLUT1^-^ areas at 7-day chase (**Fig. 3F**). Accordingly, the number of tdTom^+^ cells in vascularized regions was more abundant at 7-day than at 2-day chase (**Fig. 3G**).

We further examined the proliferation of tdTom^+^ HIF-lineage cells. Echoing our culture results of growth-arrested state, tdTom^+^ cells expressed low levels of Ki67 (**Fig. 3H**). tdTom^+^ cells also displayed KDM3A upregulation and H3K9me2 remodeling with distinct spatial pattern: H3K9me2^hi^ in pseudo-palisading hypoxic regions and H3K9me2^low^ in adjacent post-hypoxic areas (**Fig. 3I, J**). H3K9me2 staining also highlighted nuclear morphological transition from rounded shape in hypoxic cells to fusiform shape in post-hypoxic cells, corresponding with the migratory phenotypes during this transition (**Fig. 3J**).

Collectively, in vivo HIF lineage tracing revealed KDM3A induction and H3K9me2 remodeling in hypoxic and post-hypoxic zones, with post-hypoxic cells maintained in growth-arrested state and undergoing morphological transformation for collective migration away from pseudo-palisading hypoxic zones towards vascularized areas.

### Post-hypoxic GBM cells evade immune cells

To examine the immune environment of post-hypoxic GBM cells, we performed tamoxifen pulse at D21 and co-IF for immune cell markers at D28 after 7-day chase. We observed spatial separations of tdTom^+^ cells from tumor-associated myeloid cells (TAMs) expressing IBA1, CD68 or CD206, and also cytotoxic T cells expressing CD8a (**Fig. 4A-C**). This suggests that post-hypoxic tdTom^+^ GBM cells may actively avoid immune surveillance.

**Figure 4.**
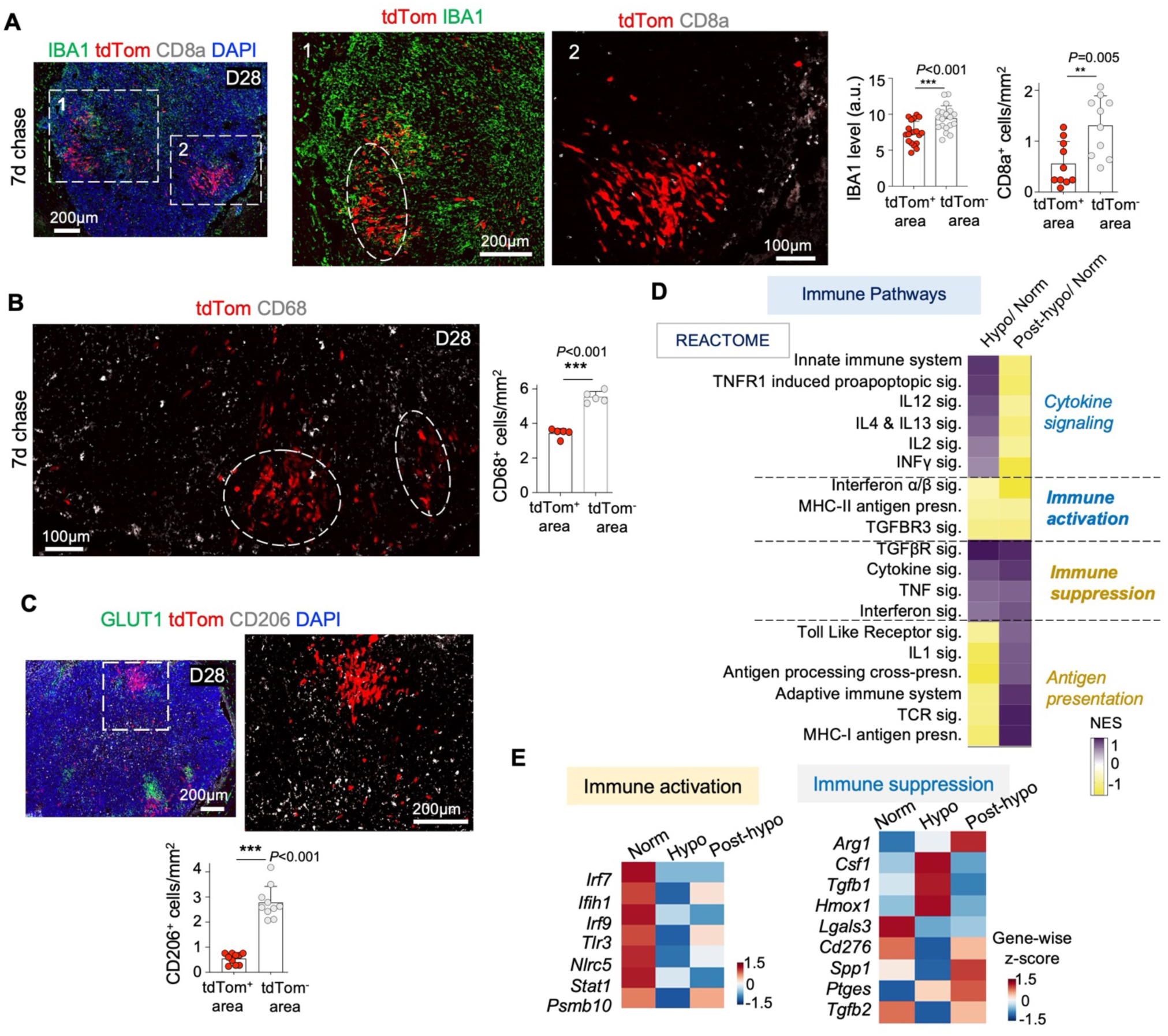
Post-hypoxic GBM cells avoid immune cell-rich areas. **A)** IF images of GL261 tumor at D28 show that spatial separation of tdTom^+^ cells from IBA1^+^ TAMs and CD8a^+^ cytotoxic T cells. Quantifications from three mice (n=19 fields per group). Unpaired two-tailed *t*-test. **B)** IF shows less infiltration of CD68^+^ TAMs in tdTom^+^ areas. Quantifications from three mice (n=5 fields per group). Unpaired two-tailed *t*-test. **C)** IF shows that tdTom^+^ GBM cells in GLUT1^-^ areas were less infiltrated by CD206^+^ TAMs. Quantifications from three mice (n=10 fields per group). Unpaired two-tailed *t*-test. **D)** Reactome analysis reveals shared but also unique enrichment of immune-related pathways in GL261 cells under hypoxia and post-hypoxia compared to normoxia. **E)** Expression analysis of selected Immune activation and Immune suppression genes in GL261 cells reveals shared and distinct gene expression patterns in hypoxia and post-hypoxia conditions compared to normoxia. Graphs show mean values ± s.d.; ***, *P*<0.001; **, *P*<0.01; *, *P*<0.05.

To understand the molecular underpinnings, we conducted comparative IPA of the DEGs in GL261 cells under different oxygen conditions. Comparative Reactome enrichment analysis revealed that both hypoxia and post-hypoxia suppressed immune activation pathways, but upregulated immunosuppressive pathways (**Fig. 4D**). Further explaining the immune avoidance of tdTom^+^ cells, post-hypoxia condition uniquely suppressed cytokine and innate immune system pathways, while antigen presentation and adaptive immune system pathways were upregulated (**Fig. 4D**). Heatmaps further highlighted that hypoxia and post-hypoxia both featured suppression of immune activation genes but activation of immunosuppressive genes (**Fig. 4E**).

### HIF lineage cells can escape radiotherapy and contribute to GBM relapse

Oxygen plays a critical role in radiation-induced DNA damage; tumor hypoxia is thus thought to contribute to radio-resistance, however, long-term lineage tracing of hypoxic GBM cells post-radiation therapy (RT) has not been established. We performed tamoxifen pulsing at D21 after GL261 transplantation and initiated one-week RT from D21 to D28 (2.5 Gy every other day, total 7.5 Gy) (**Fig. 5A**). IF imaging showed shrinkage of tumor post-RT and notably survival of tdTom^+^ hypoxia-lineage cells, but the proportion of tdTom^+^ area appeared reduced post-RT (**Fig. 5B**). This may reflect growth-arrested state of tdTom^+^ cells but also radio-sensitivity due to metabolic stress despite activation of DNA repair/stress response pathways.

**Figure 5.**
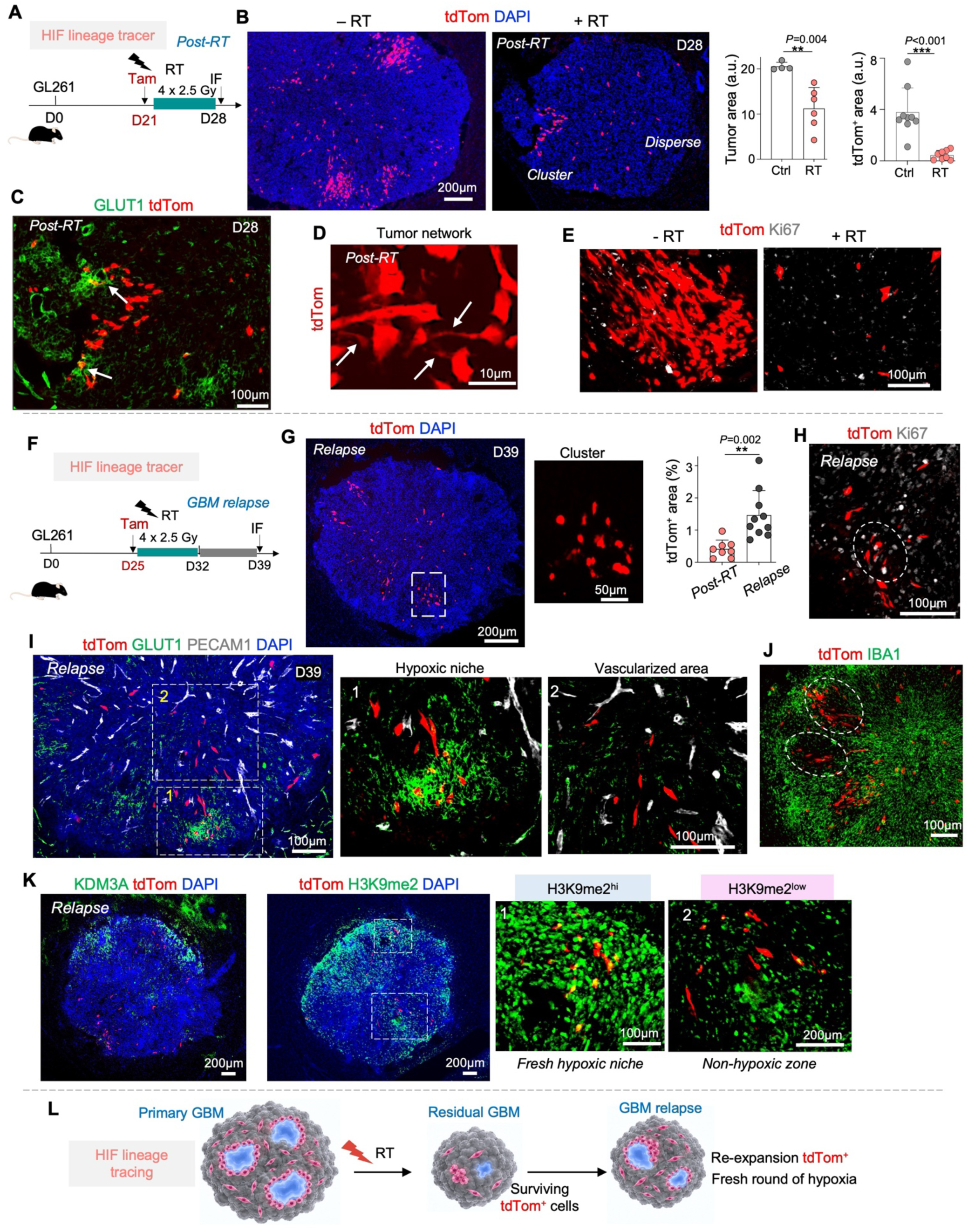
HIF-lineage cells escape radiotherapy and contribute to GBM relapse. **A)** Left, experimental scheme of one wk irradiation (RT, 2.5 Gy every other day, total 7.5 Gy) starting at D21 after intracranial transplantation of GL261 engineered with HIF lineage tracer. Tamoxifen pulse (50 mg/kg, i.p.) at D21 and tumor examination at D28. **B)** Fluorescence imaging and quantification reveal reduced tumor area after one week of RT. While a subset of tdTom^+^ cells survived RT, the tdTom^+^ area was reduced after RT. Quantifications of tumor areas from three mice (n=4-6 fields per group). For tdTom^+^ area, quantifications from three mice (n=8-9 fields per group). Unpaired two-tailed *t*-test. **C)** IF staining shows that surviving tdTom^+^ cells post-RT were largely GLUT1^-^, with few GLUT1^+^ (arrows) at D28. **D)** High-magnification image reveals surviving tdTom^+^ cells post-RT extended long processes to form tumor network. **E)** Immunostainings show that tdTom^+^ cells maintain low Ki67 levels post-RT at D28. **F)** Experimental timeline of RT and tamoxifen pulse and chase in GBM relapse. **G)** IF reveals surviving tdTom^+^ cells in recurrent GBM. Magnified image shows clustered tdTom^+^ cells. Quantification from three mice (n=8-10 fields for each condition). Unpaired two-tailed *t*-test. **H)** tdTom^+^ cells in recurrent GBM expressed proliferation marker Ki67. **I)** IF image and magnified views of relapsed GL261 tumor at D39 show dispersed tdTom^+^ cells in vascularized areas (PECAM1^+^) or aggregated tdTom^+^ cells in hypoxic zones (GLUT1^+^), indicating fresh round of hypoxia exposure. **J)** Re-expanded tdTom^+^ cells in relapsed GBM were spatially separated from Iba1^+^ TAMs. **K)** IF images of recurrent GBM show KDM3A expression at tumor periphery. Clustered tdTom^+^ cells displayed H3K9me2^hi^ (indicating fresh hypoxic niche), whereas dispersed tdTom^+^ cells displayed H3K9me2^low^. **L)** Diagram illustrating progression of post-hypoxia tdTom^+^ GBM cells during RT and GBM relapse. Graphs show mean values ± s.d.; ***, *P*<0.001; **, *P*<0.01; *, *P*<0.05.

Surviving tdTom^+^ cells in the residual GBM post-RT ranged from dispersed to clustered spatial pattern (**Fig. 5B**). Post-RT GBM harbored minimal active hypoxic zones (GLUT1^+^), echoing our previous finding using the HRE-UnaG reporter ^5^. The majority of surviving tdTom⁺ cells were post-hypoxic (GLUT1^-^), with few double positive cells (**Fig. 5C**), suggesting that post-hypoxic GBM cells seemed more capable of surviving RT than hypoxic cells. The clustered tdTom^+^ cells were interconnected by long processes, reminiscent of tumor microtubes ^18^ (**Fig. 5D**). Surviving tdTom^+^ cells were largely Ki67^-^, thus in a sustained growth-arrested state (**Fig. 5E**), and they resided near TAMs and CD8a^+^ T cells (**Fig. S7A**, **B**), unlike in primary GBM where they avoided immune cells (see Fig. 4).

We next conducted long-term tracking of tdTom^+^ cells in GBM relapse (**Fig. 5F**). We found that tdTom^+^ cells re-expanded and the proportion of the tdTom^+^ area rose from 0.5% to 1.5% from immediately post-RT to 1-wk after relapse (**Fig. 5G**). Consistently, tdTom^+^ cells resumed proliferation (**Fig. 5H**), and formed clusters in GLUT1^+^ hypoxia zones away from vasculature, indicating a fresh round of hypoxia and development of new hypoxic niches in relapsed GBM (**Fig. 5I**). In contrast, dispersed tdTom⁺ cells remained non-hypoxic (GLUT1⁻) and resided near blood vessels (**Fig. 5I**). Notably, re-expanded tdTom^+^ cells re-established spatial separation from TAMs and CD8a^+^ T cells (**Fig. 5J**; **Fig. S7C**). Relapsed GBM also displayed high KDM3A expression at tumor periphery; whereas H3K9me2^hi^ was detected in clustered tdTom⁺ cells (KDM3A inactivation in re-established hypoxic zones) and H3K9me2^low^ in dispersed tdTom⁺ cells (**Fig. 5K**).

Together, these results illustrate that a subpopulation of post-hypoxic GBM cells can survive RT and contribute to tumor relapse, while fresh hypoxic zones re-emerge in recurrent GBM, marked by KMD3A induction and H3K9me2^hi^ state (**Fig. 5L**).

### KDM3A inhibition reawakens post-hypoxic cells and enhances radiosensitivity

To examine the impact of KDM3A inhibition on GBM progression, we initiated one-week treatment of IOX1 (10 mg/kg, i.p. daily) from D21 to D28 in GL261-bearing mice, together with tamoxifen pulsing at D21 for hypoxia lineage tracing (**Fig. 6A**). Confirming the in vivo efficacy of IOX1 for KDM3A inhibition, H3K9me2 levels were markedly elevated (**Fig. 6A**). IOX1 treatment also increased the proliferation of tdTom^+^ cells (**Fig. 6C**), in line with the in vitro results. Strikingly, IOX1 treatment also markedly increased infiltration of CD8a^+^ T cells (**Fig. 6C**). Thus, KDM3A inhibition restored H3K9me2 levels and re-awakened growth-arrested hypoxia-exposed GBM cells, while arousing immune activation, with a net result of larger tumor size (**Fig. 6D**) following 1-week IOX1 treatment.

**Figure 6.**
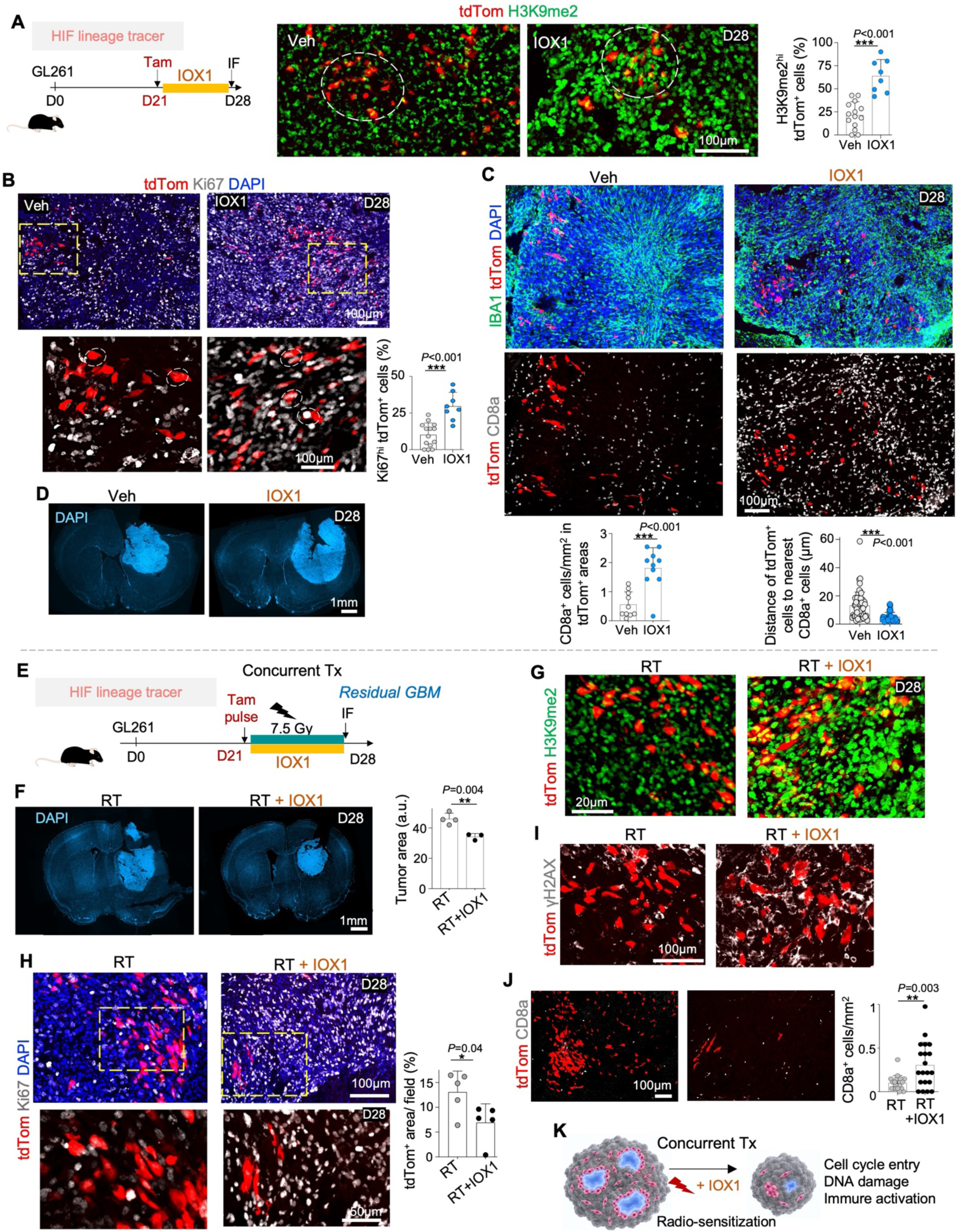
KDM3A inhibition reverses growth-arrest of post-hypoxic GBM cells and increases radiosensitivity. **A)** Left, experimental scheme of one week IOX1 treatment from D21 to D28 after intracranial transplant of GL261 engineered with HIF lineage tracer, with tamoxifen pulse (50 mg/kg, i.p.) at D21 and chase until D28. Right, IF images show elevated H3K9me2 levels in GBM after IOX1 treatment, including tdTom^+^ cells at 7-day chase. Quantification from three mice for each cohort (n=8-14 fields per treatment group). Unpaired two-tailed *t*-test. **B)** IF shows that IOX1 treatment increased Ki67 in tdTom^+^ cells at D28. Quantification from three mice for each cohort (n=8-14 fields per condition). Unpaired two-tailed *t*-test. **C)** IF at D28 shows that IOX1 treatment increased infiltration of CD8a^+^ cytotoxic T cells compared to control tumor (n=10 fields per condition). tdTom^+^ GBM cells were in closer proximity to CD8a^+^ T cells upon IOX1 treatment (n=46-57 cells per condition). Quantification from three mice for each cohort. Unpaired two-tailed *t*-test. **D)** Overview images show that one week of IOX1 treatment leads to a net increase of GL261 tumor growth. **E)** Experimental scheme for treatment of mice carrying GL261 transplants with radiation therapy (RT, 2.5 Gy every other day, total 7.5 Gy) or concurrent IOX1+RT for one week, starting at D21. **F)** Overview images show reduced tumor area with concurrent IOX1+RT treatment. **G)** IF shows higher H3K9me2 levels in GBM treated with concurrent IOX1+RT than RT alone. **H)** IF shows that concurrent treatment led to increased Ki67 levels, but decreased abundance of tdTom^+^ cells compared to RT monotherapy. Quantification from three mice for each cohort (n=5 fields per condition). Unpaired two-tailed *t*-test. **I)** Immunostainings show elevated DNA damage marker γH2AX in GBM cells after concurrent IOX1+RT treatment. **J)** Increased infiltrating CD8a^+^ T cells in GBM after concurrent IOX1+RT treatment. Quantification from n=3-4 mice per condition. Unpaired two-tailed *t*-test. **K)** Illustration summarizing the effects of concurrent IOX1+RT for GBM. Graphs show mean values ± s.d.; ***, *P*<0.001; **, *P*<0.01; *, *P*<0.05.

Reawakening from growth-arrest may increase radiosensitivity. Consistent with this prediction, concurrent treatment with IOX1 and RT (2.5 Gy every other day, total of 7.5 Gy) significantly reduced tumor burden compared to RT monotherapy (**Fig. 6E, F**). H3K9me2 levels were elevated in the RT+IOX1 cohort compared to RT alone, confirming effective in vivo KDM3A inhibition (**Fig. 6G**).

Notably, whereas proliferation marker Ki67 was increased in the IOX1+RT cohort as compared to RT monotherapy, the proportion of tdTom^+^ cells surviving the concurrent therapy was reduced (**Fig. 6H**). Surviving tdTom^+^ cells in the IOX1+RT cohort were largely dispersed, non-proliferative (Ki67⁻), and non-hypoxic (GLUT1⁻), indicating sustained growth-arrest (**Fig. 6H**). They also showed higher γH2AX levels, indicating increased radiation-induced DNA damage with concurrent therapy (**Fig. 6I**). Also, more infiltrating CD8a^+^ T cells were found in the IOX1+RT cohort (**Fig. 6J**). Together, these data indicate that IOX1 treatment radio-sensitizes GBM by reawaking quiescent post-hypoxic cells while reducing DNA repair capacity and activating immune cells (**Fig. 6K**).

Finally, we examined GBM relapse at 1-week after RT monotherapy or after concurrent IOX1+RT therapy with IOX1 treatment continued through D35 (**Fig. 7A**). In the relapsed GBM after IOX1+RT, H3K9me2 levels were higher than in the RT cohort (**Fig. 7B**). Surviving tdTom^+^ cells re-expanded in both cohorts, but the proportion of tdTom⁺ cell remained significantly reduced in the IOX1+RT cohort even though continued IOX1 treatment during GBM relapse increased Ki67 in tdTom^+^ cells (**Fig. 7C, D**). Overall tumor burden in the IOX1+RT cohort reached comparable sizes as in the RT-monotherapy cohort (**Fig. 7E**). Thus, continued IOX1 treatment during GBM relapse maintained high H3K9me2 levels and increased proliferation of GBM cells after concurrent IOX1+RT treatment. The therapeutic efficacy of KDM3A inhibition therefore appears optimal when administered concurrently with RT.

**Figure 7.**
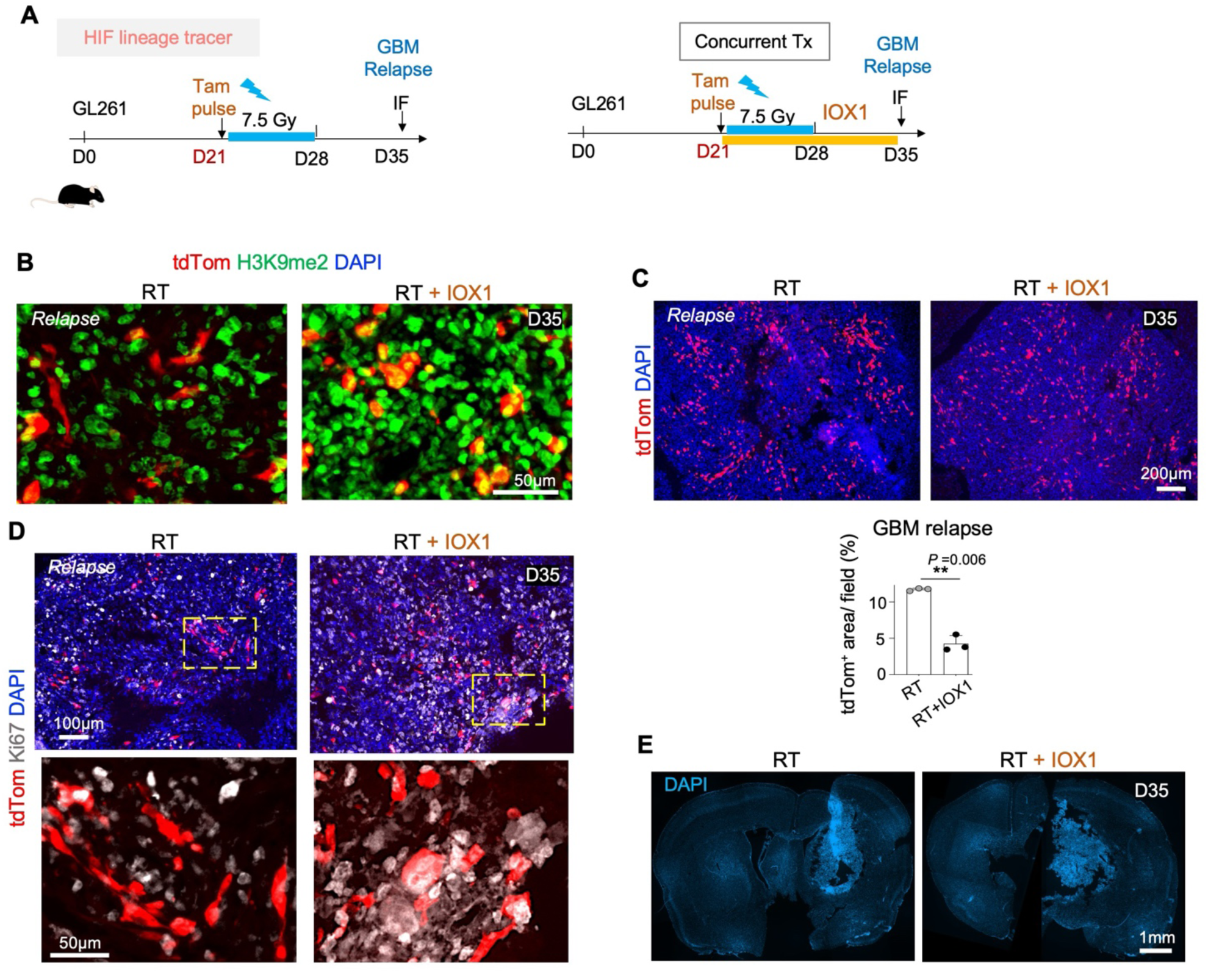
Re-expansion of surviving HIF lineage cells in recurrent GBM. **A)** Experimental scheme of GBM relapse study, after one week RT monotherapy (2.5 Gy every other day, total 7.5 Gy), or concurrent IOX1+RT, followed by continued IOX1 treatment during GBM relapse. **B)** IF of relapsed GL261 tumor at D35 shows elevated H3K9me2 in the RT + IOX1 cohort compared to RT monotherapy. **C)** Relapsed GL261 tumor shows reduced proportion of tdTom⁺ cells in the concurrent cohort compared to RT only. Quantification from n=3 mice for each condition. Unpaired two-tailed *t*-test. **D)** Increase of Ki67 levels in IOX1+ RT cohort, including tdTom^+^ cells. **E)** Overview images show relapsed GBM reaching similar sizes in the IOX1+RT cohort with continued IOX1 treatment compared to RT only cohort. Data graphs represent mean values ± s.d.; ***, *P*<0.001; **, *P*<0.01; *, *P*<0.05.

## DISCUSSION

Therapy resistance remains a major barrier for GBM treatment, underscoring the urgent need for strategies to sensitize tumors to standard therapies. Here, we identify an epigenetic axis, centered on KDM3A-driven H3K9me2 remodeling, that governs the proliferative and stress response of hypoxia-exposed GBM cells, with important implication for therapy resistance and GBM relapse. We demonstrate that KDM3A locks post-hypoxic GBM cells in a quiescent but stress-resilient and immunosuppressive state. Inhibition of KDM3A reversed this epigenetic programming and erased the ‘post-hypoxic memory’, thereby radio-sensitizing post-hypoxic GBM cells by awakening them from dormant, therapy-resistant and immune-evasive state.

GBM cells respond to hypoxia and reoxygenation by altering gene expression, and histone modifications may serve as a higher-order orchestrator of large-scale transcriptional shifts ^19^. Histone methylation is particularly sensitive to oxygen tension since KDMs (Jumonji C domain-containing histone lysine demethylase) require molecular oxygen for catalytic activity ^9^. A short-term exposure to hypoxia can trigger a rapid increase in histone methylation marks within 30 minutes, even before HIF-1α stabilization ^20^; hence, chromatin can “sense oxygen levels” via JmjC enzymes, akin to how HIF-1/2α sense oxygen tension via PHD enzymes. This creates a direct link between oxygen availability and histone methylation landscape. But so far, alteration of KDMs and histone marks in hypoxia-exposed GBM cells and their roles in therapy resistance and GBM relapse have not been well-studied.

By screening differentially expressed histone modifiers in hypoxic GBM cells in GL261 transplant model engineered with the HRE-UnaG hypoxia reporter ^5^, we uncovered a specific upregulation of *Kdm3a* in response to hypoxia. Since the enzymatic activity of KDM3A requires oxygen, H3K9me2 displayed a dynamic remodeling in accordance with oxygen tension (i.e., H3K9me2^hi^ in hypoxia but H3K9me2^low^ in post-hypoxia) in both mouse and human patient-derived GBM cell lines, in vivo transplant models, as well as in human GBM specimens. Using a newly designed HIF-lineage reporter, our studies establish H3K9me2 as a reliable histone marker distinguishing hypoxia from post-hypoxia, adding an important tool for the research field beyond conventional methods of immunostaining for HIF of other hypoxia markers, which face the challenge of high background and inability to identify post-hypoxic cells.

H3K9me2 is a repressive histone modification for transcriptional silencing and heterochromatin organization and is implicated in cellular quiescence ^21,22^. However, the consequences of the bi-phasic pattern of H3K9me2^hi^ in hypoxia but H3K9me2^low^ in post-hypoxia has not been investigated for its impact on GBM expansion and therapy resistance. Our results extend earlier reports on hypoxia-induced repressive histone methylation such as H3K27me3 and H3K9me2/3 through oxygen-sensitive JmjC histone demethylases ^23,24^ by linking for the first time KDM3A/H3K9me2 with growth-arrest and DNA repair-competence and immune-evasion of post-hypoxic GBM cells.

Our study also introduces a genetic HIF lineage reporter tool for long-term tracing of post-hypoxic tumor cells during tumor expansion and recurrence post-therapy. Previous studies on tumor hypoxia have relied on in vitro assays in hypoxic chambers or in vivo histochemistry for HIF or hypoxia marker genes, providing only a snapshot of acute hypoxic state. The HIF lineage reporter allows us to trace the cell fate of post-hypoxic GBM cells to understand their proliferative states, migration patterns, immune cell interactions, as well as therapy resistance and contribution to tumor recurrence. During the transition from hypoxia to post-hypoxia, the HIF lineage reporter helped to identify a biphasic H3K9me2 remodeling (H3K9me2^hi^ to H3K9me2^low^), along with morphological transformation (rounded shape to fusiform alignment in chain-migration), and spatial re-localization (from pseudo-palisades to vascularized but immune cell-poor area), while sustaining a growth-arrested state.

Notably, only a subpopulation of tdTom^+^ HIF-lineage cells survived irradiation, signifying vulnerability despite upregulation of DNA damage repair and stress response genes. Surviving tdTom^+^ cells post-RT formed clusters by extending long processes, consistent with a recent report on therapy resistance of GBM cells connected via tumor microtubes ^18^. Surviving tdTom^+^ cells re-expanded during GBM relapse by re-entering cell cycle, with new rounds of hypoxia exposure and H3K9me2 remodeling, potentially providing another therapeutic opportunity to sensitize recurrent GBM to therapy. Thus, hypoxia-induced epigenetic configuration continues during and after therapy, with post-hypoxic cells incorporated into newly formed hypoxic niches, leading to continued spatial evolution of tumor microenvironment.

The sustained growth arrest of post-hypoxic GBM cells indicates that dormancy is not merely a passive consequence of oxygen deprivation but rather an actively maintained cell state. Post-hypoxic cells are characterized by active engagement of cell cycle checkpoint, DNA damage sensing, base excision repair, and immunosuppression signaling. Of note, KDM3A-mediated ‘post-hypoxic memory’ is distinct from HIF-mediated hypoxic gene programs since KDM3A is inactive during hypoxia. Thus, while both hypoxic and post-hypoxic GBM cells share similar growth-arrest and stress resilience features, they engage distinct individual genes for cell cycle checkpoints and DNA damage repair. Thus, ‘post-hypoxic memory’ is distinct from ‘hypoxia memory’ (retention of hypoxia-induced gene programs even after reoxygenation) through KDM3A activation and H3K9me2 remodeling. This distinction suggests that different therapeutic strategies are needed to target hypoxic and post-hypoxic GBM cells. Hypoxia and post-hypoxia also engage distinct mechanisms for immunosuppression: our previous study showed that hypoxic GBM cell attract and sequester TAMs and cytotoxic T cells to hypoxic niches and program them into immunosuppressive state ^5^, while the current study shows that post-hypoxic cells spatially separate from immune cells.

Our study also highlights a link between growth-arrest and DNA damage repair, both involving KDM3A function in post-hypoxic GBM cells. This link illustrates dual mechanisms of therapy resistance by staying quiescent but stress resilient. One interesting question is whether forced activation of KDM3A would be able to lock GBM cells in a quiescent state, potentially reducing tumor growth, but with the caveat that the enhanced DNA-repair competence may render residual tumors harder to treat. Future gain-of-function studies will help to address this question and also delineate whether non-histone protein demethylation mediated by KDM3A ^25^ may play a role in this process.

It is notable that KDM3A inhibition alone is insufficient to curb GBM progression. In fact, treatment with KDM3A-inhibitor IOX1 reawakens post-hypoxia cells, while reducing DNA-repair competence and increasing T cell infiltration, with the net result of increased tumor size after one week of IOX1 treatment. However, combined therapy of IOX1 plus irradiation significantly reduced tumor burden, revealing the radio-sensitizing effect of IOX1. While IOX1 can inhibit other KDMs, in hypoxic GBM cells, only KDM3A is significantly upregulated, and IOX1 is most effective against KDM3A. Future gene silencing studies during post-hypoxia can help to pinpoint KDM3A-specific functions. In addition to *Kdm3a*, *Jmj6* is also upregulated in hypoxic GBM cells; whether JMJ6-mediated histone arginine demethylation or hydroxylation also enhance cell adaptions to hypoxia awaits further studies. Our ongoing spatial transcriptomics analyses, combined with hypoxia lineage tracing, will further clarify the relationship between post-hypoxic cell state and GBM transcriptional program on a single-cell level.

In summary, our study uncovers an epigenetic ‘post-hypoxic memory’ driven by oxygen-sensitive epigenetic remodeler KDM3A to lock post-hypoxic GBM cells in a growth-arrested but DNA repair-competent and immune-evasive state. KDM3A inhibition reverses epigenetic reprogramming and reawakens post-hypoxic cells, thereby sensitizing GBM to radiotherapy.

## METHODS

### Mice

C57BL/6J wild-type mice were obtained from The Jackson Laboratory. Immunocompromised ICR-SCID mice were obtained from Taconic Biosciences. Mice were housed in a climate-controlled, pathogen-free facility under a 12-h light/dark cycle, with unrestricted access to food and water. All animal procedures were performed in accordance with protocols approved by the Institutional Animal Care and Use Committee (IACUC) of the Icahn School of Medicine at Mount Sinai.

### GBM cell lines

The murine high-grade glioma cell line GL261 ^26^ was obtained from the National Cancer Institute repository. The murine CT2A high-grade glioma cell line ^27^ was provided by Dr. Roger Abounader. The murine glioma stem cell line W-GSC6 (from RCAS-PDGFB and -shP53 induced tumor ^28^) was provided by Dr. Dolores Hambardzumyan. All murine GBM models were of C57BL/6 genetic background. The human GBM stem cell line SD3 was obtained from Dr. Santosh Kesari and has been characterized previously by our team ^10,12^.

The GL261 and CT2A lines were maintained in DMEM supplemented with GlutaMAX (Gibco), 10% fetal bovine serum (FBS; Thermo Fisher Scientific), and 1% penicillin-streptomycin (Gibco). For long-term storage, cells were cryopreserved in medium containing 10% DMSO. After thawing, cells were passaged at least twice before experimental use.

Glioma stem cell lines W-GSC6 and SD3 cells were grown as adherent cultures on laminin-coated dishes in Neurocult human NS-A proliferation media (Stemcell Technologies) with 0.0002% heparin, 10 ng/ml bFGF, and 20 ng/ml EGF. Cells were passaged by dissociation with Accutase (Gibco).

### Human GBM patient tissue

Formalin-fixed paraffin embedded (FFPE) sections from de-identified human GBM patients were obtained from Dr. Nadejda Tsankova (Dept. of Pathology, Mount Sinai). Patient 471: 70 year old female, recurrent grade 4 IDH-wildtype GBM; patient 862: 59 year old female, primary grade 4 IDH-wildtype GBM.

### Generation of lentiviral reporters

The plasmid for the lentiviral HRE-UnaG HIF reporter (derived from a plasmid from Kiefer laboratory ^29^) has been described previously ^5^ (deposited as pLenti-HRE-dUnaG, Addgene #124372). A C-terminal cMyc tag allows also indirect detection of UnaG by immunofluorescence (less bleaching and fading than native UnaG protein). The pLenti-HRE-CreERT2 plasmid for the HIF lineage tracer system was cloned by replacing UnaG via Gateway cloning with a CreERT2 cDNA (deposited as Addgene #159426). These lentiviral constructs also carry a puromycin-resistance gene for selection of transduced cells (1 µg/ml puromycin (Gibco).

Lentiviral particles were produced by transfecting HEK293T cells (Lenti-X, Takara) with plasmid encoding lentivirus and envelope plasmid pMD2.G and packaging plasmid psPAX2 (Addgene #12259 and #12260, respectively; deposited by Didier Trono, EPFL Lausanne). Media supernatants were collected 2-3 days after transfection, and lentiviral particles were concentrated by ultracentrifugation.

### Knock-in of LSL-tdTomato reporter into Rosa26 locus

For knock-in of a CAG-lox-stop-lox tdTomato reporter cassette into the mouse Rosa26 locus (*Gt(ROSA)26Sor*), we transfected GL261 GBM cells with plasmids pX330-sgR26 (guide RNA: ACTGGAGTTGCAGATCACGA, targeting intron 1 of *Rosa26*; deposited as Addgene #264516) and Ai9 (targeting vector with reporter cassette and neomycin resistance; Addgene #22799) ^30^. Clones were selected with G418 (200 µg/ml) treatment and screened by genomic PCR for correct insertion. Next, targeted GL261 cells were transduced with Lenti-HRE-CreERT2 in presence of polybrene (5 µg/ml). Selection of cells with puromycin (1 µg/ml) was initiated 48 h later. After one week of puromycin selection, cells were maintained in medium containing 0.5 µg/ml puromycin to lower the risk of silencing of the lentiviral reporter. Subclones were tested for activation of the tdTomato hypoxia lineage reporter by incubation for 24 h at 1% O_2_ in a hypoxia chamber (Biospherix) and concurrent treatment with 0.5 µM 4-OHT.

### In vitro hypoxia and reoxygenation experiments

Glioma cells were plated in 8-well chamber slides (5,000 cells /well) and cultured for 2 days. To induce the hypoxia condition, slides were placed in a hypoxia chamber (1% oxygen; Biospherix) for 2 days. Chamber slides were the moved to a regular incubator for reoxygenation for 2 further days. Measurement of proliferation of cells by EdU incorporation was performed with Click-it Plus EdU Cell Proliferation Kit (Invitrogen). Cellular oxidative stress was assessed with CellRox Green dye (Invitrogen).

### Intracranial transplantation of GBM cells

Mice were anesthetized in an induction chamber with 2.5% isoflurane / oxygen mixture and secured to a stereotaxic apparatus (Stoelting). Anesthesia was maintained with a 1.5% isoflurane/oxygen mixture, which was delivered via a nose cone. A lubricant ophthalmic ointment (Artificial Tears, Akorn) was applied to prevent corneal drying. A cranial hole was drilled through a scalp incision 2.0 mm lateral and 0.5 mm posterior to bregma. GBM cells (10^5^ cells) suspended in 5 µl PBS were then injected through the hole at a depth of 3.2 mm using a 10 µl gas tight syringe (Hamilton) attached to the stereotaxic apparatus and a Nanomite programmable syringe pump (Harvard Apparatus) with an infusion rate of 1 µl/min. After injection, the syringe was incrementally raised over a period of 5 min. Scalp incision was sealed using a tissue adhesive (Vetbond, 3M).

### Immunostaining

Mice carrying intracranial GBM transplants were intracardially perfused with PBS followed by 4% PFA/PBS. Brains were harvested and fixed overnight in 4% PFA/PBS followed by successive overnight incubations in 12.5% and 25% sucrose/PBS. Brains were then embedded in O.C.T compound (Fisher Scientific) and frozen on dry ice. Cryosections of 20 µm thickness were cut using a cryostat (Leica) and collected in anti-freeze media (25% glycerol, 30% ethylene glycol and 0.05 M phosphate buffer) and stored at -20°C.

For immunofluorescence, floating sections were blocked for 1 h in blocking buffer (PBS with 5% donkey serum and 0.3% Triton X-100), then incubated overnight with primary antibodies in antibody dilution buffer (PBS with 1% BSA and 0.3% Triton X-100), followed by staining with Alexa-labeled secondary antibodies (Jackson ImmunoResearch) for 2 h and counterstaining with DAPI (Invitrogen). Sections were washed in PBS and mounted with Fluoromount G (Southern Biotech).

For immunofluorescence of GBM patient FFPE sections, sections were first deparaffinated in an ethanol series and then subjected to antigen retrieval was performed with Visucyte basic antigen retrieval reagent (R&D Systems) at 95 °C for 30 min, followed by cooling down to room temperature for 20 min. Other immunofluorescence steps were performed as described above.

Primary antibody information (with host species and dilution):

anti-cMyc, Novus NB600-335 (goat, 1:100);

anti-GLUT1, eBioscience MA5-31960 (rabbit, 1:200);

anti-IBA1, Fujifilm Wako 019-19741 (rabbit, 1:500);

anti-Ki67, Abcam ab15580 (rabbit, 1:200);

anti-PECAM1, Abcam ab28364 (rabbit, 1:50);

anti-CD8a, eBioscience 14-0081-82 (rat, 1:100);

anti-CD206, R&D Systems, AF2535 (Mouse, 1:100);

anti-CD68 (FA-11), Bio-Rad, MCA1957GA (1:100);

anti-KDM3A, Proteintech 128355-1-AP (rabbit, 1:200);

anti-H3K9me2, Active Motif 39754 (rabbit, 1:500);

anti-Phospho-Histone H3 (Ser10), Invitrogen MA5-15220 (mouse, 1:100);

anti-γH2AX (Ser139), Santa Cruz sc-517348 (mouse, 1:50);

anti-53BP1; Novus NB100-304 (rabbit, 1:100).

### Irradiation and IOX1 treatments

Mice bearing GBM tumors were divided into Control, RT only, IOX only and RT+IOX1 cohorts. Mice were irradiated in a X-Rad 320 device (Precision X-Ray) with a lead shield placed over the body of to only expose heads to radiation.

Treatment was administered two or three weeks after intracranial transplantation to allow for tumor establishment. Mice were irradiated three of four time with a 2.5 Gy dose every other day.

Mice in the IOX1 cohort were treated with IOX1 (10 mg/kg i.p.; MedChemExpress) every day for two weeks. Mice in the RT+IOX1 treatment cohort were injected daily with IOX1 (10 mg/kg) for two weeks and were concurrently treated with RT.

### Image quantification

Image data were quantified with the FIJI package of Image J (version 2.16.0/1.54p).

### RNA-seq

Bulk RNA-seq of cultured GL261 murine GBM cells was performed with cells under six conditions: with vehicle at normoxia, with IOX1 at normoxia, with vehicle at 1% hypoxia, with IOX1 at 1% hypoxia, with vehicle after reoxygenation, and with IOX1 after reoxygenation. Total RNA was collected and processed for RNA-seq on a Illumina platform (Psomagen).

### Bioinformatic analysis

The cell states of cells from scRNA-seq data were analyzed according to signatures defined by Neftel et al. ^6^. For mesenchymal-like (MES-like) state, the signature MES2 was applied. The cell cycle signature was derived from study of Nomura et al. ^16^.

Differential expression analysis of bulk RNA-seq data was performed using DESeq2 (version 1.46.0). Principal component analysis was performed on the 500 most variable genes, and heatmaps of row z-scored expression values were generated with pheatmap (version 1.0.13) with Ward’s hierarchical clustering. Volcano plots and PCA plots were generated with ggplot2 (4.0.2).

Preranked gene set enrichment analysis was performed with fgsea (version 1.32.0), with genes ranked by the DESeq2 Wald statistics for each contrast. Reactome gene sets were obtained from the MSigDB C2 collection (version 2025.1.Hs) and mapped to mouse orthologs using msigdbr (version 25.1.1, *Mus musculus*). Analyses were run on predefined subsets of Reactome pathways related to cell cycle and checkpoint control, and to DNA damage response and repair.

Pathway enrichment and comparative analyses were performed using Ingenuity Pathway Analysis (IPA; QIAGEN, www.ingenuity.com), with results reported as activation z-scores. Further Gene Ontology (GO) and pathway enrichment analyses were performed using the Enrichr platform (maayanlab.cloud/Enrichr/). Enrichr results are presented as a combined score, calculated as the log of the Fisher’s exact test *P* value multiplied by the z-score of deviation from the expected rank.

Additional gene set enrichment analysis (GSEA) of gene lists ranked by expression changes was performed with the GSEA platform (www.gsea-msigdb.org/gsea/index.jsp). The GlioVis data portal was used for visualization and analysis of brain tumor patient expression datasets (gliovis.bioinfo.cnio.es/). The Ivy GAP database was used for GBM anatomical transcriptional analysis (glioblastoma.alleninstitute.org).

### Hypoxia signature analysis in spatial transcriptomics data

Visium spatial transcriptomics data from 30 glioblastoma sections ^14,15^ were normalized and log-transformed, and copy-number alterations (CNAs) were inferred using infercnvpy (v0.4.2) with a 250-gene sliding window and two normal cortex samples as reference. Spots with chromosome 7 gain/chromosome 10 loss CNA scores at or above the section-specific median were classified as malignant, and gene program scores were calculated using Scanpy (v1.9.8), following conversion of mouse-derived signatures to human orthologs. Malignant spots were classified as hypoxia signature-high (≥80th percentile) or -low for each hypoxia program, with four groups defined by combined signature status for pairwise program comparisons. Program scores were averaged within each group per section (≥5 spots) and compared using paired two-sided Wilcoxon signed-rank tests with Holm correction for four-group comparisons, supplemented by unpaired Mann-Whitney U and Kruskal-Wallis tests.

### Statistical analysis

Statistical analyses were performed using GraphPad Prism 11 software. Bar graphs represent means and error bars represent standard deviation (SD). Comparisons between two groups were performed using Student’s *t*-test to assess if two experimental groups were significantly different from each other, or using ANOVA for three or more groups. *P* < 0.05 was considered statistically significant. The GraphPad Prism setting NEJM (New England Journal of Medicine) was applied for reporting of *P* values. *P* < 0.05, *; *P*< 0.01, **; *P* < 0.001, ***.

### Declaration of use of generative AI

During manuscript preparation, the authors used the image-generation functionality of ChatGPT to generate and edit conceptual schematics. The authors defined the scientific content, reviewed and revised all generated material.

## ACKNOWLEDGEMENTS

This work was supported by National Institutes of Health NINDS grant R01NS134159 (to H.Z.) and R21NS125700 (to H.Z and R.H.F.).

We thank Dolores Hambardzumyan, Montserrat Puigdelloses Vallcorba, and Roger Abounader for providing murine GBM cell lines.

## AUTHOR CONTRIBUTIONS

A.S., R.H.F. and H.Z. conceptually designed the study, planned the experiments and wrote the manuscript. A.S., C.S., M.E., S.L., N.S., S.N., T.J.S. and V.M. performed and analyzed the main experiments in the study. M.E. and L.S. processed and performed initial analysis of GL261 bulk RNA-seq data, with downstream analysis performed by A.S. Human Visium spatial transcriptomic data were processed and analyzed by N.S. and A.M.T., with input from A.S. N.S., A.S., A.M.T. and R.H.F. interpreted the spatial transcriptomic findings. N.M.T. and T.J.S. provided human GBM samples and performed histological assessment. A.S., C.S., A.L., and S.N. performed immunostaining and histological analysis.

## DATA AND CODE AVAILABILITY

RNA-seq data has been deposited in NCBI Gene Expression Omnibus database under accession number GSE355810. This paper does not report original code. Any additional information required to reanalyze the data reported in this paper is available from the lead contact upon request.

---

**Figure S1.**
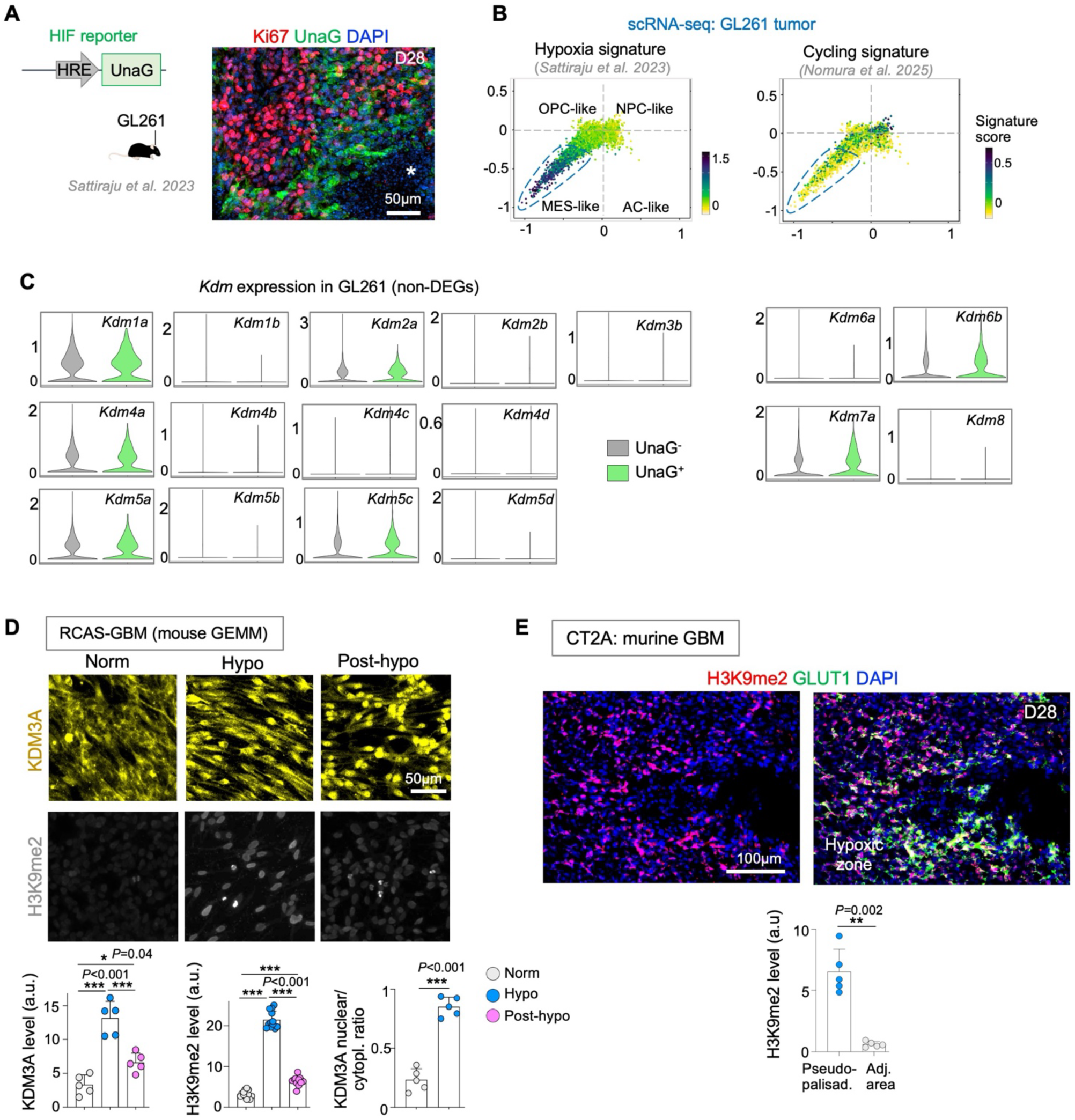
Hypoxic GBM zones are quiescent and display H3K9me2 remodeling. **A)** Intracranial murine GL261 GBM at day 28 (D28) after transplant. The HRE-UnaG reporter reveals hypoxic UnaG^+^ GBM cells in pseudo-palisading region (asterisk) that express low levels of proliferation marker Ki67. **B)** Single cell RNA-seq data of GL261 tumor, analyzed for cell states defined by Neftel et al., reveal that cells in mesenchymal (MES)-like state display high enrichment score for hypoxia signature and low enrichment score for cycling signature. **C)** Violin plots show no significant change of expression of other KDM family genes in UnaG^+^ and UnaG^-^ GBM cells based on scRNA-seq of GL261 tumor. **D)** Immunostaining of murine W-GSC6 line derived from RCAS-GBM shows upregulation of KDM3A protein in both hypoxia and post-hypoxia, while H3K9me2 displayed high levels in hypoxic condition but low levels in post-hypoxia. Also note nuclear translocation of KDM3A in post-hypoxia. Quantifications from three independent cultures each (n=5-12 fields per condition). One-way ANOVA followed by Tukey’s multiple-comparisons test. **E)** Immunostaining of in vivo CT2A murine GBM model at D28 after intracranial transplant shows H3K9me2^hi^ in GLUT1^+^ hypoxic zone in pseudo-palisading region. Graphs show mean values ± s.d.; ***, *P*<0.001; **, *P*<0.01; *, *P*<0.05.

**Figure S2.**
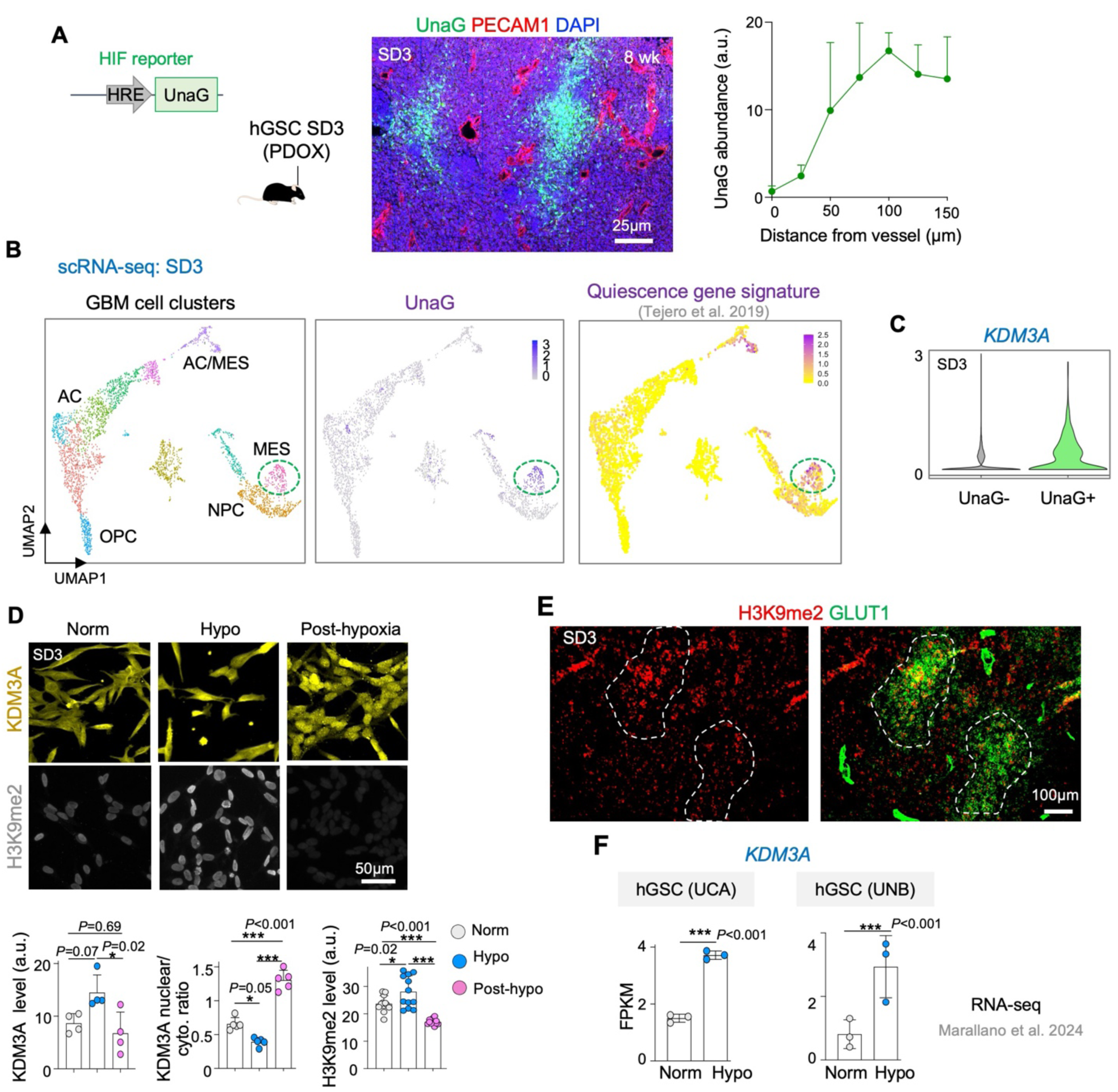
Hypoxic state in patient-derived GBM model is associated with quiescence and H3K9me2 remodeling. **A)** IF of intracranial human GSC SD3 GBM engineered with HRE-UnaG reporter at 8 wk after transplant shows UnaG^+^ GBM cells in hypoxic zones in vascular pool area. **B)** Analysis of scRNA-seq data of SD3 tumor reveals high enrichment score of Quiescence signature (Tejero et al., 2019) in UnaG^+^ GBM cells. Analysis of GBM cell states (*Neftel et al.*, 2019) reveals that UnaG^+^ GBM cells display mesenchymal (MES)-like cell state. AC, astrocyte-like; OPC, Oligodendrocyte progenitor cell-like; NPC, neural progenitor cell-like. **C)** Higher expression of *Kdm3a* in UnaG^+^ than UnaG^-^ GBM cells in human SD3 PDOX model based on scRNA-seq data. **D)** IF of human GSC line SD3 shows upregulation of KDM3A in both hypoxic and post-hypoxic conditions, while H3K9me2 displayed biphasic remodeling: high in hypoxia but low in post-hypoxia. Note nuclear translocation of KDM3A in post-hypoxia. Quantifications from three independent cultures each (n=5-15 fields per condition). One-way ANOVA followed by Tukey’s multiple-comparisons test. **E)** Immunostaining of SD3 tumor at 8 wk after intracranial transplant shows high levels of H3K9me2 in GLUT1^+^ hypoxic zones. **F)** Human GSC lines UCA and UNB show elevated expression of *KDM3A* when cultured under hypoxia. Quantifications from three independent cultures (n=3). Unpaired two-tailed *t*-test. Graphs show mean values ± s.d.; ***, *P*<0.001; **, *P*<0.01; *, *P*<0.05.

**Figure S3.**
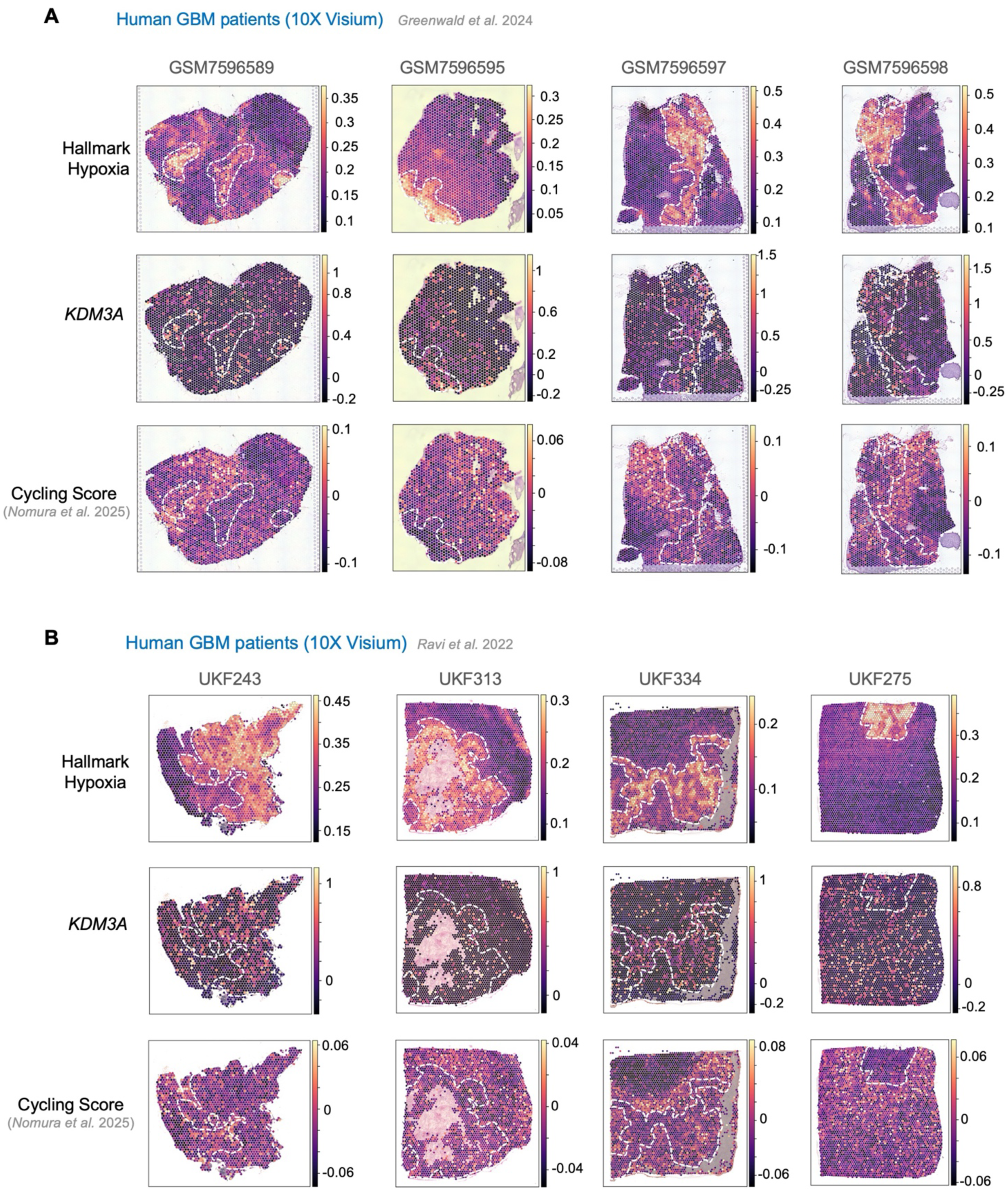
Spatial sequencing of human GBM reveals *KDM3A* upregulation and low cycling score in hypoxic zones. A, **B)** 10X Visium data of GBM patient specimens from two independent studies (*Greenwald et al.*, 2024 (A); *Ravi et al.*, 2022 (B) show upregulation of *KDM3A* in tumor areas with high enrichment scores for Hallmark Hypoxia signature but low enrichment scores for cycling signature (*Nomura et al.*, 2025).

**Figure S4.**
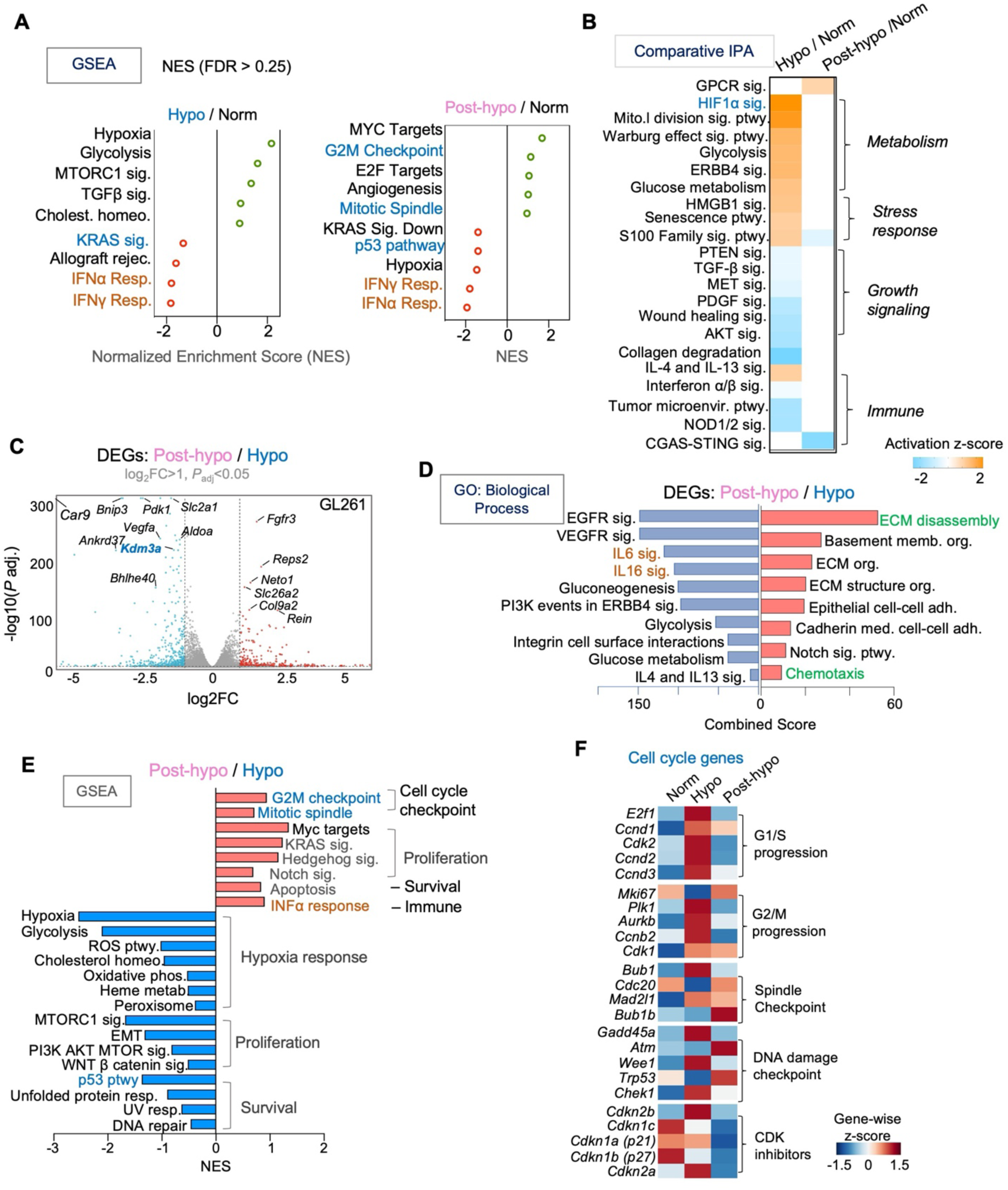
Common and distinct genes pathways in hypoxic and post-hypoxic GBM cells feature cell cycle checkpoint, DNA damage repair, and immune signaling. **A)** GSEA showing enrichment of common and unique pathways in hypoxia and post-hypoxia compared to normoxia. **B)** Comparative IPA of DEGs reveals high activation z score for metabolism and stress response in hypoxic cells, while post-hypoxic cells display enrichment for growth signaling and immune pathways. **C)** Volcano plot showing DEGs of post-hypoxia vs. hypoxia in GL261 cells. Log_2_FC >1, *P* <0.05. **D)** GO Biological Process enrichment analysis reveals ECM reorganization and chemotaxis pathways that are featured in post-hypoxia. **E)** GSEA shows differential gene pathways in post-hypoxia vs. hypoxia in GL261 cells featuring cell cycle checkpoint, immune, and cell survival. **F)** Heatmap shows expression of cell cycle and DNA repair related genes in GL261 cells under different oxygen conditions.

**Figure S5.**
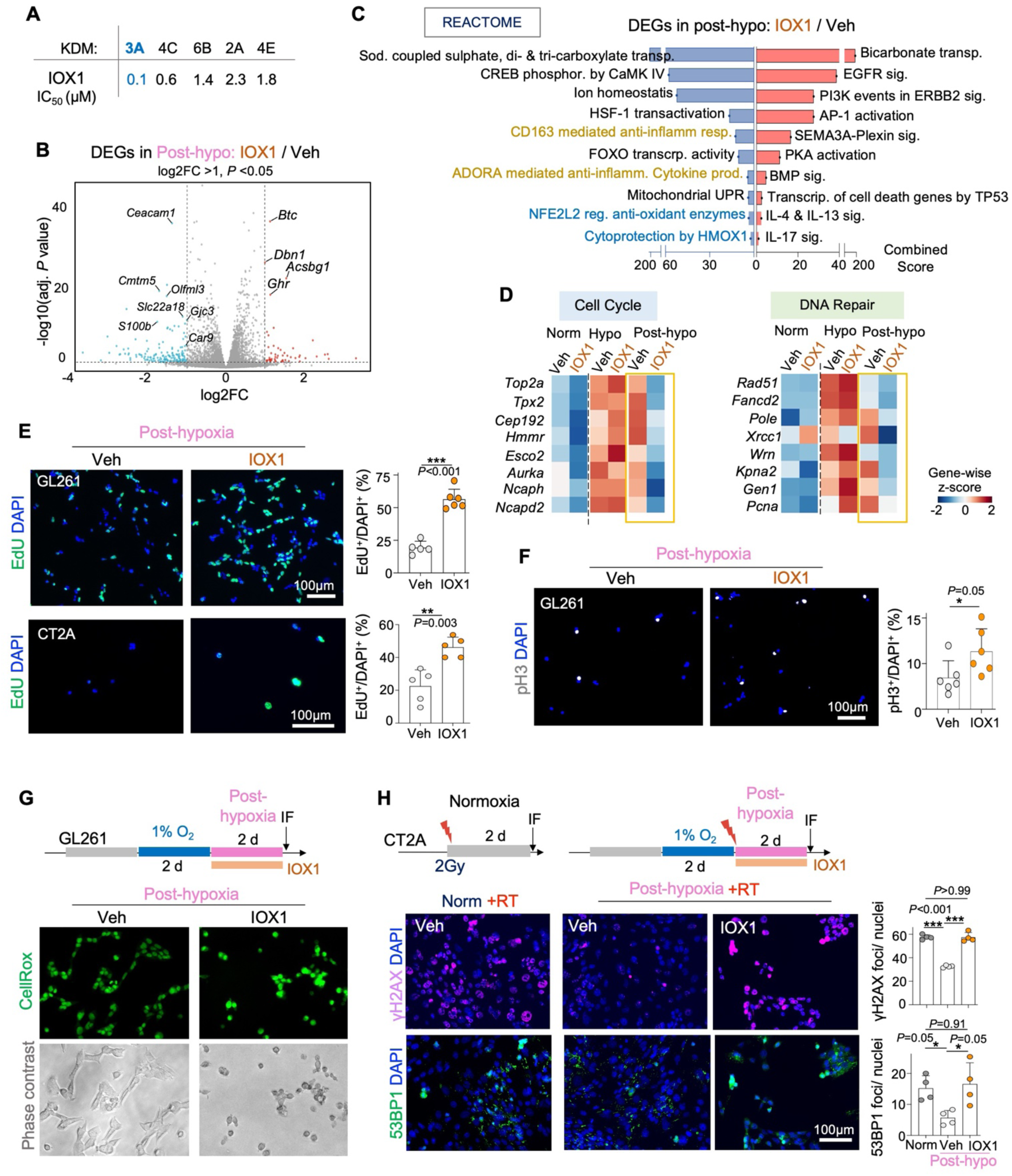
KDM3A inhibition by IOX1 restores H3K9me2 levels and reawaken post-hypoxic GBM cells while reducing stress coping capability. **A)** Table showing higher potency of IOX1 for KDM3A as compared to other KDM paralogs. **B)** Volcano plot showing DEGs of IOX1-treated vs. vehicle-treated post-hypoxic GL261 cells. Log_2_FC >1, *P* <0.05. **C)** Reactome analysis reveals the impact of IOX1 treatment on post-hypoxic GBM cells. **D)** Heatmaps show upregulation of cell cycle and DNA repair genes in both hypoxia and post-hypoxia, which was reversed by IOX1 under post-hypoxia but not hypoxia condition. **E)** IOX1 treatment of murine GL261 cells increased cell cycle progression into S-phase in post-hypoxic condition, shown by EdU incorporation. Quantification from three independent cultures (n=3-4 fields per condition). Unpaired two-tailed *t*-test. **F)** IOX1-treated GL261 cells in post-hypoxic condition show increased M-phase marker pH3. Quantification from three independent cultures (n=6 fields per condition). Unpaired two-tailed *t*-test. **G)** Live-cell imaging of GL261 cells labeled with reactive oxygen species (ROS)-sensitive dye CellRox revealed that IOX1 treatment increased ROS stress in post-hypoxia. **H)** Immunostaining of cultured murine CT2A GBM cells irradiated with 2 Gy in normoxia showed increased levels of DNA damage/repair markers γH2AX and 53BP1. Both markers were reduced in post-hypoxia condition, but IOX1 treatment markedly increased γH2AX and 53BP1 levels. Quantification from three independent cultures (n=4 fields per condition). One-way ANOVA followed by Tukey’s multiple-comparisons test. Graphs show mean values ± s.d.; ***, *P*<0.001; **, *P*<0.01; *, *P*<0.05.

**Figure S6.**
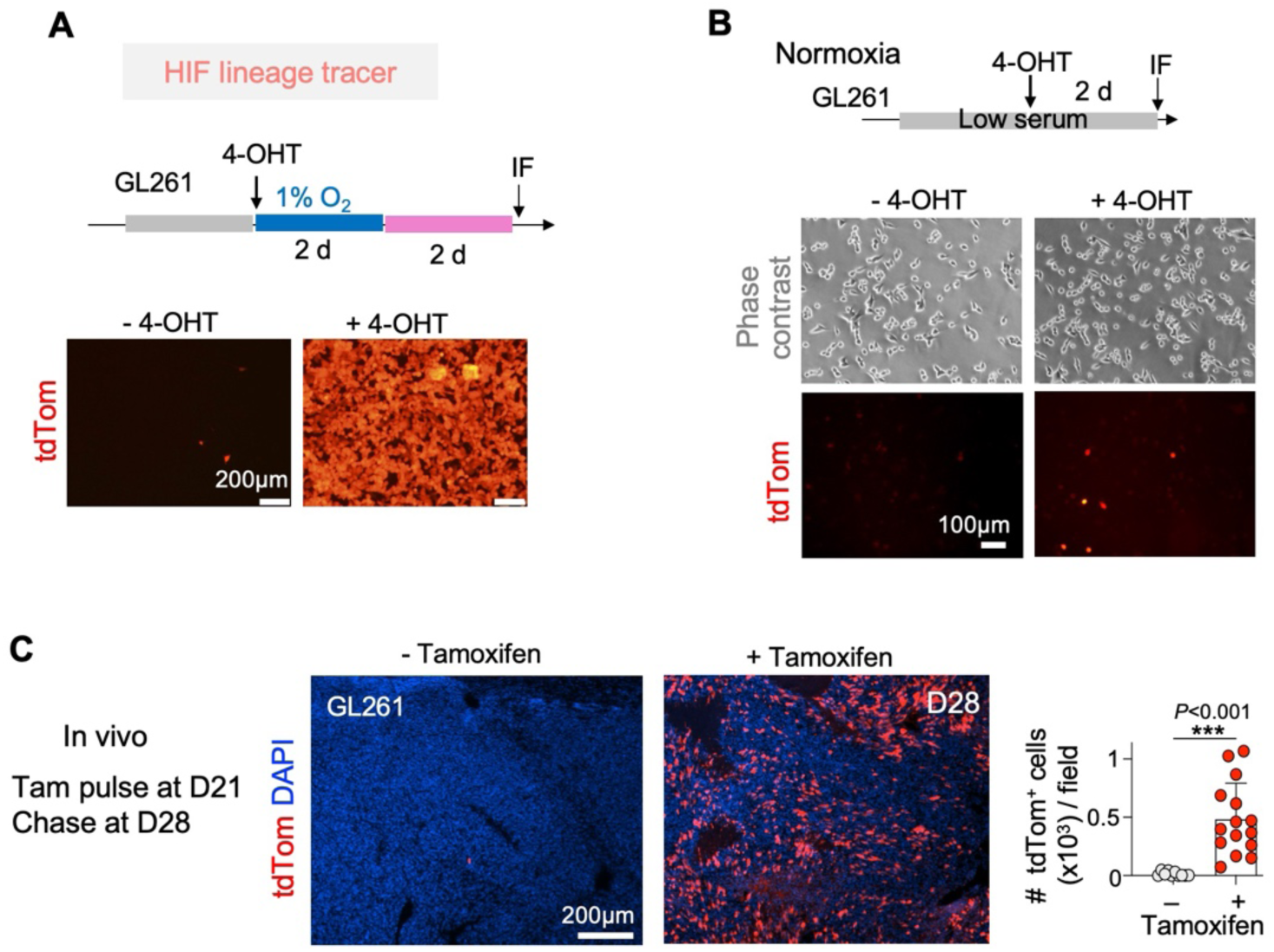
HIF lineage tracer labels post-hypoxia GBM cells. **A)** Top, experimental timeline of cultured GL261 cells with tamoxifen (4-OHT) pulse and chase study. Bottom, fluorescence imaging revealed abundant tdTom^+^ HIF-lineage cells in post-hypoxic GBM cells at 2-day chase upon addition of 4-OHT. Minimal tdTom^-^ cells were present without 4-OHT administration. **B)** Top, experimental timeline. Bottom, fluorescence imaging reveals low background leakage of tdTom^+^ HIF-lineage cells in normoxia at 2-day chase with 4-OHT addition under low serum media. Only few tdTom^-^ cells were present without 4-OHT administration. **C)** Immunostaining of intracranial GL261 tumor at D28 after transplant revealed abundant tdTom^+^ HIF lineage cells with tamoxifen administration, but almost none without tamoxifen. Quantification from three independent cultures (n=10-15 fields per group). Unpaired two-tailed *t*-test. Graphs show mean values ± s.d.; ***, *P*<0.001; **, *P*<0.01; *, *P*<0.05.

**Figure S7.**
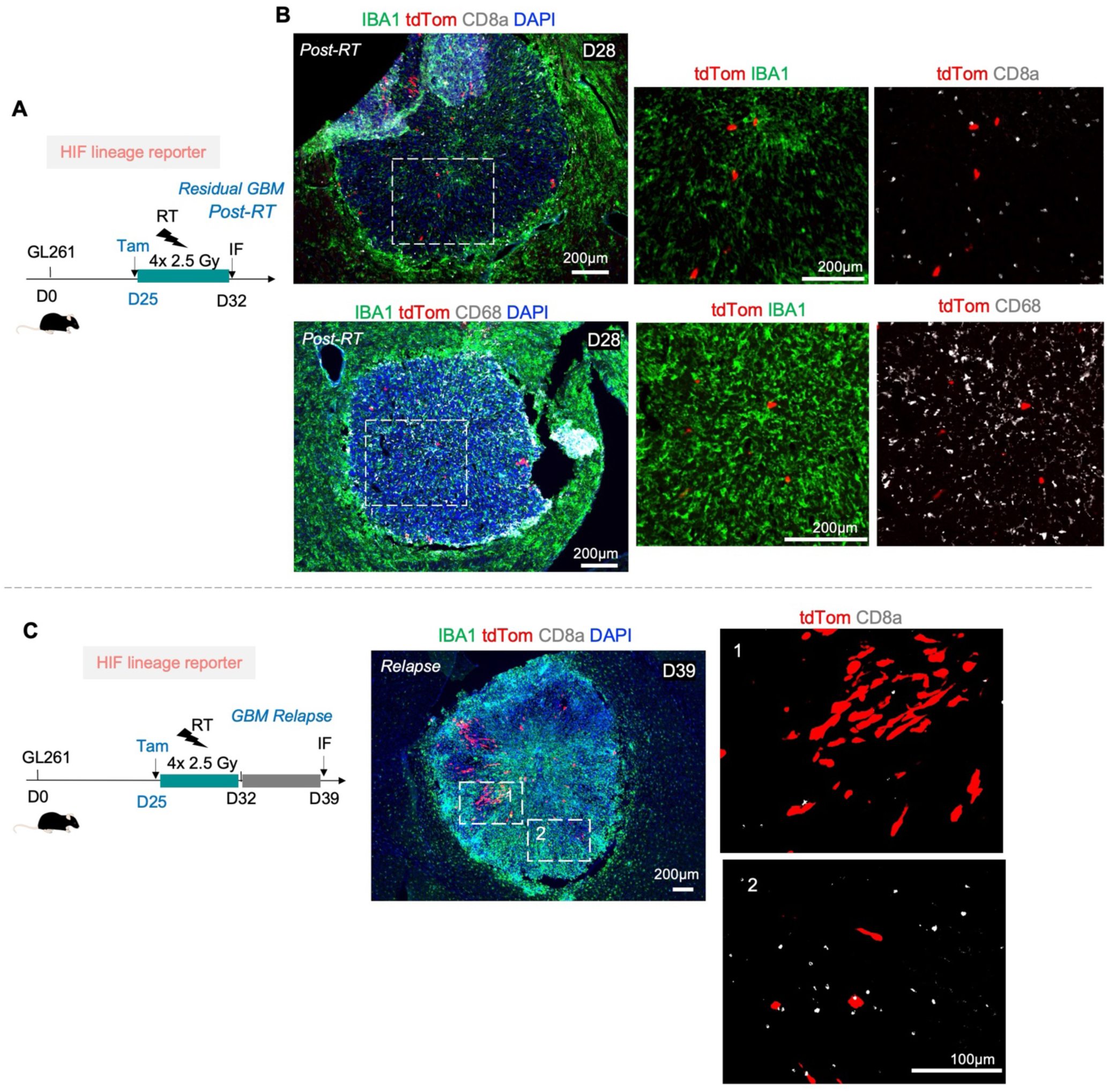
Survival of HIF lineage cells post-RT and re-expansion in GBM relapse. **A)** Experimental scheme of one week RT treatment (10 Gy) from D25 to D32 after intracranial transplant of GL261 engineered with HIF lineage tracer, with tamoxifen pulse (50 mg/kg, i.p.) at D25 and chase analysis at D32. **B)** IF shows surviving tdTom^+^ post-hypoxia GBM cells in residual GBM post-RT, with CD8a^+^ cytotoxic T cells and CD68^+^ TAMs nearby. **C)** Left, experimental scheme of one week RT of mice bearing GL261 transplants, starting at D25, and relapse period from D32 to D39. Center, immunofluorescence shows that IBA1 and CD8a positive immune cells are largely excluded from relapsing tdTom^+^ tumor cells. Right side, Enlarged images of relapsed GBM show CD8a^+^ T cells excluded from dense tdTom^+^ relapsing tumor cells (Top image) as compared to areas with sparse tdTom^+^ cells (Bottom image).

**Figure S8.**
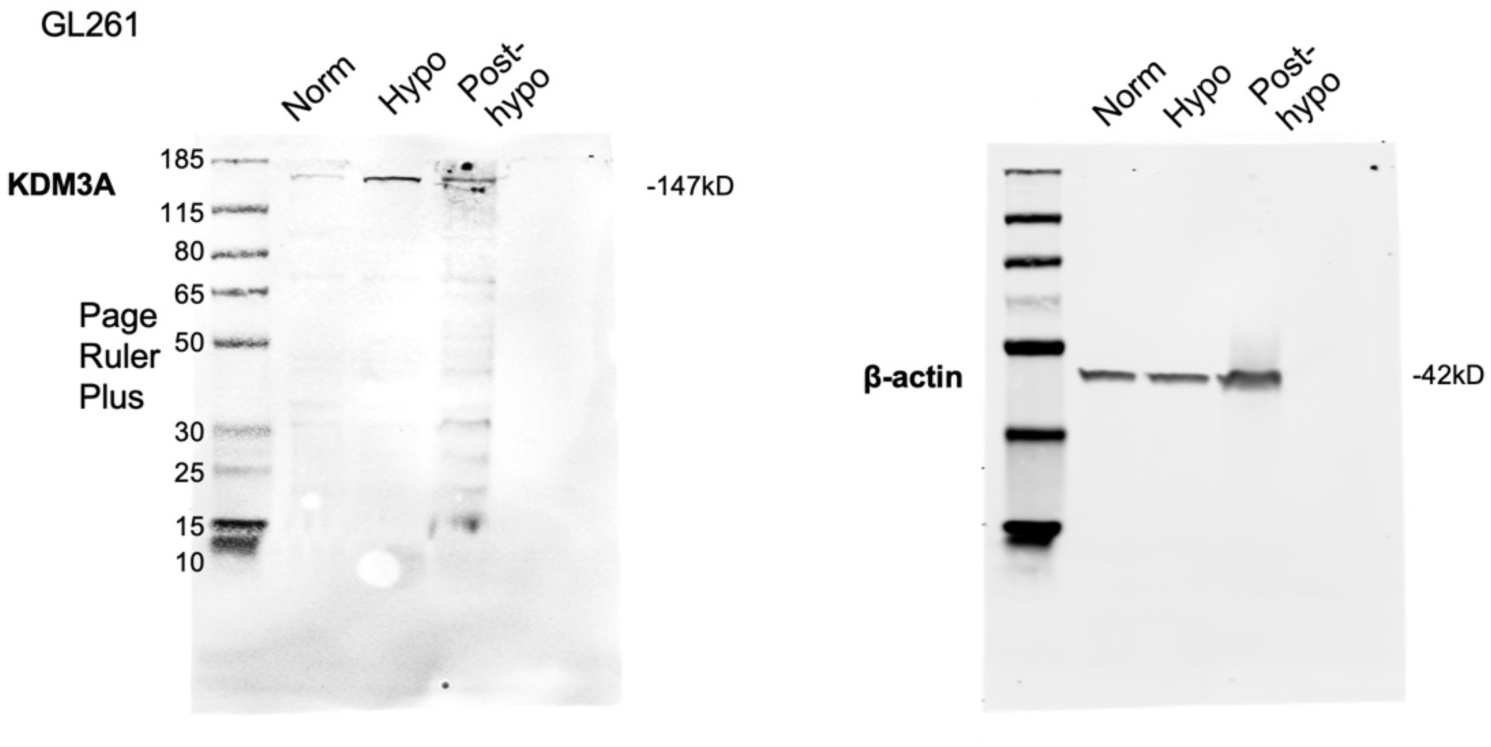
Uncropped Western blot.

